# Progenitor fibroblast dysregulation in the skin in systemic sclerosis

**DOI:** 10.64898/2026.12.14.774017

**Authors:** Robert Gniadecki, Dylan Hennesey, Mohammed Osman

## Abstract

**Background:** Systemic sclerosis (SSc) is a progressive, life-limiting fibrotic disease in which dermal fibroblasts play a central pathogenic role. Although differentiated myofibroblasts are conventionally viewed as the primary effectors, the upstream mechanisms driving persistent stromal dysregulation remain unclear.

**Methods:** We integrated single-cell transcriptomes of human dermal fibroblasts across SSc, hypertrophic scar, keloid, and normal skin alongside bulk and sorted CD90+ SSc fibroblast cohorts (n = 93 donors), quantifying transcriptional polarity, per-cell RNA output, gene-length-dependent transcriptional decline (GLTD), genomic feature enrichment, and lineage architecture across universal multipotent fibroblast progenitors (UMF) and differentiated myofibroblasts.

**Results:** Unlike scar and keloid, which showed upregulation-dominant transcriptomes and nearly doubled per-cell transcript content, SSc fibroblasts exhibited downregulation of core transcriptional regulators and uncompensated contraction of mature long transcripts independent of intronic reads, RNA dilution, or somatic mutations. Across SSc donors, long-gene loss correlated with lower *KMT2C* expression and was coupled to the HUSH surveillance module (*TRIM28* and *MPHOSPH8*). These changes tracked with intronic LINE-1 density while sparing GC-rich, R-loop-prone, and super-enhancer loci. Within the dermal lineage, chromatin-regulator depletion and transcript-length contraction were confined to apical UMF progenitors and undetectable at q < 0.05 in differentiated myofibroblasts, whereas composite pseudosenescence expanded toward the differentiated pole across cohorts.

**Conclusions:** SSc fibroblasts are characterized by a hierarchically polarized stromal lesion in which chromatin dysregulation, HUSH-coupled intronic LINE-1 vulnerability, and long-gene transcriptional decline reside in UMF progenitors, while pseudosenescence accumulates in differentiated myofibroblasts, positioning progenitor chromatin maintenance at the origin of SSc fibrosis.

## Introduction

Despite recent advances in therapies, systemic sclerosis (SSc) continues to carry the highest mortality among autoimmune connective tissue diseases [1,2]. Its pathogenesis is driven primarily by progressive, irreversible tissue fibrosis rather than purely inflammatory injury. Conventionally, SSc fibrosis is viewed as a maladaptive wound-healing response triggered by autoimmune vascular damage, with myofibroblasts acting as downstream effectors of an immunological insult [3]. Yet broad immunosuppression rarely arrests established skin or lung fibrosis, and the durable cutaneous remodelling achieved by autologous haematopoietic stem-cell transplantation points strongly suggests that the primary pathology may be present within the stromal compartment [1,2].

Growing evidence implicates cell-autonomous genome and stress-response abnormalities in SSc dermal fibroblasts [4]. Whole-genome sequencing of SSc skin fibroblasts has revealed clonal expansions carrying an elevated burden of clock-like somatic mutations characteristic of chronic endogenous oxidative DNA damage, alongside endoplasmic reticulum stress, mitochondrial dysfunction, and a stress-adapted, apoptosis-resistant “pseudosenescent” phenotype defined by sustained integrated stress response and interferon signalling without irreversible proliferative arrest [4]. However, our recent single-cell transcriptomic comparison of SSc, hypertrophic scar, keloid, and healthy skin showed that beyond a shared core matrix-producing programme, progressive SSc and localized reparative scarring differ in remarkably few canonical signalling pathways (namely type I interferon and ATF4 stress response pathways). Although these changes are important, they are insufficient to explain their profound divergence in clinical course and treatment resistance [4].

Because chromatin regulators safeguard both transcriptional fidelity and genome stability across critical cell-fate transitions, we asked whether SSc diverges from physiological wound repair at the level of global transcriptional maintenance and progenitor hierarchy rather than terminal myofibroblast signalling. To examine this question further, we integrated multi-cohort single-cell and sorted fibroblast transcriptomes across SSc, hypertrophic scar, keloid, and normal skin, evaluating global transcriptional features associated with cellular senescence (gene-length-dependent transcriptional decline - GLTD, intronic retroelement surveillance) [5–10], and lineage architecture from universal multipotent fibroblast progenitors (UMF) to differentiated myofibroblasts. Our findings show that chromatin regulatory depletion and long-gene transcriptional loss are concentrated within the apical UMF progenitor pool, whereas composite pseudosenescence expands toward differentiated myofibroblasts, defining SSc as a hierarchically polarized disorder of progenitor chromatin maintenance.

## Results

### Transcription regulators are coordinately downregulated in SSc fibroblasts

In our multi-cohort single-cell transcriptomic atlas of human dermal fibroblasts, systemic sclerosis (SSc) exhibited a striking transcriptional asymmetry, opposite to that of reparative fibrosis (hypertrophic scars and keloids) [4]. Donor-level pseudobulk comparisons against normal skin identified 1,429 downregulated and 810 upregulated genes in SSc (FDR ≤ 0.05, |log2FC| ≥ 0.25). This polarity was even sharper at single-cell resolution, where downregulated transcripts outnumbered upregulated transcripts approximately threefold in SSc, whereas upregulated transcripts exceeded downregulated transcripts by roughly two orders of magnitude in hypertrophic scars and keloids (Supplementary Fig. S1 and Supplementary Table S2).

Pathway over-representation analysis revealed that SSc-downregulated genes were heavily enriched for core transcriptional machinery. Gene Expression (Transcription) was the single most enriched term across all annotation databases (FDR = 1.4 × 10^−9^), followed by sequence-specific RNA polymerase II cis-regulatory DNA binding, RNA polymerase II-mediated transcription, and Nuclear Lumen and nucleolar components (Fig. 1a). In contrast, transcriptional regulation was absent among the top downregulated pathways in reparative fibrosis: hypertrophic scars showed depletion of Mitochondrial Matrix/Membrane components and Ubiquitin-Dependent Catabolism, whereas keloids showed depletion of mitochondrial compartments, translation, and Ribosome Biogenesis. Pre-ranked gene set enrichment analysis across the full transcriptome confirmed this divergence: Regulation of DNA-Templated Transcription and Regulation of Gene Expression were significantly depleted in SSc, yet enriched in both hypertrophic scars and keloids, whereas peptide biosynthetic Processes moved in the opposite direction whereby they were more enriched in SSc and conversely depleted in both reparative conditions (Fig. 1b; Supplementary Fig. S2). Hence, downregulation of the transcriptional regulatory apparatus distinguishes SSc from localized scar-forming responses.

**Figure 1.**
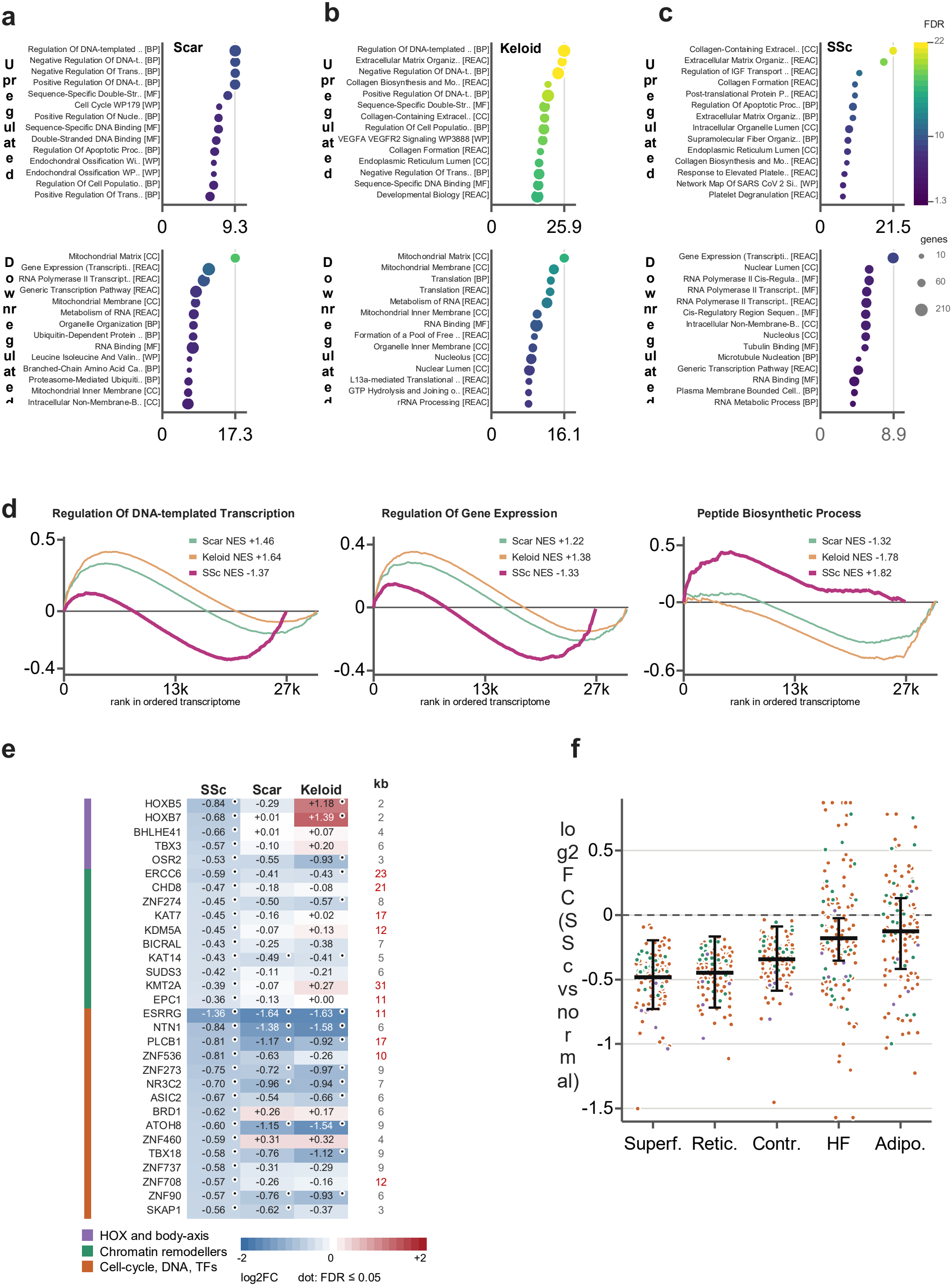
Transcription regulators are coordinately downregulated in SSc fibroblasts. (a–c) Functional over-representation among genes upregulated (top) and downregulated (bottom) in hypertrophic scar **(a)**, keloid **(b)**, and systemic sclerosis (SSc; **(c)**) relative to normal skin (Benjamini-Hochberg FDR ≤ 0.05, |log2FC| ≥ 0.25), tested against the expressed background of each comparison. Five annotation sources were queried under a single Benjamini-Hochberg correction across 9,912 terms (5 to 2,000 genes): GO Biological Process [BP], GO Cellular Component [CC], GO Molecular Function [MF], Reactome [REAC], and WikiPathways [WP]. Up to fourteen top enriched terms are plotted per panel ranked by −log10 FDR (x-axis), with source database in brackets, dot colour indicating −log10 adjusted *P* value, and dot area scaling with overlapping gene count. **(d)** Gene set enrichment analysis (GSEA) running enrichment scores across the donor-level ranked transcriptome for three representative pathways, comparing SSc (thick magenta curve) with hypertrophic scar (green) and keloid (orange); normalised enrichment scores (NES) are indicated per condition, and the nine remaining pathways are shown in Supplementary Fig. S2. **(e)** Donor-level log2FC across SSc, hypertrophic scar, and keloid for the thirty largest reductions among the 134 SSc-downregulated genes annotated to Regulation of DNA-Templated Transcription (GO:0006355), grouped by functional class (left colour bar: HOX and body-axis patterning factors, chromatin remodellers, and cell-cycle, DNA-structure, and transcription factors). Dots mark FDR ≤ 0.05, and the right-hand column lists union exonic length in kb (highlighted in red where ≥ 10 kb); the complete 134-gene list is provided in Supplementary Table S1. **(f)** Subtype-resolved log2FC (SSc versus normal) for all 134 downregulated transcriptional regulators across superficial (Superf.), reticular (Retic.), contractile (Contr.), hair-follicle-associated (HF), and adipogenic (Adipo.) fibroblasts, coloured by functional class. Horizontal black bars and error bars denote the mean and 95% confidence interval across 200 resamples of six donors per arm (the maximum balanced sample size across subtypes); perivascular fibroblasts (one normal donor in dataset-matched controls) and mitotic fibroblasts (below the per-donor minimum cell threshold) were excluded. Throughout, single-cell expression represents donor-level composition-invariant pseudobulk profiles constructed as the unweighted mean of superficial, reticular, and contractile units (33 SSc versus 20 dataset-matched normal donors from GSE138669 and GSE249279; 6 hypertrophic scar and 6 keloid donors each versus 28 normal donors), evaluated by two-sided Welch t-test with Benjamini-Hochberg correction.

To resolve these changes at the gene level, we classified the 134 downregulated genes annotated to Regulation of DNA-Templated Transcription into functional modules; namely: HOX and body-axis patterning factors, chromatin remodellers, histone-modifying enzymes and cofactors, and cell-cycle and DNA-structural regulators (Fig. 1c; Supplementary Table S1). The orphan nuclear receptor *ESRRG* showed the steepest reduction (log_2_FC = −1.36), followed by NTN1, PLCB1, and the zinc-finger repressors ZNF536 and ZNF273, alongside chromatin modifiers (*KMT2A*, *KDM5A*, *KAT7*, *KAT14*, *CHD8*, *EPC1*, *SUDS3*, and the Polycomb cofactor *MTF2*) and developmental patterning factors (*HOXB5*, *HOXB7*, *TBX3*, *OSR2*, and *BHLHE41*). We evaluated these changes independently across the two SSc cohorts that were reanalyzed in this study and identified consistent changes within the 134-gene panel, with 97% of genes reduced in GSE138669 (mean log_2_FC = −0.235; Wilcoxon *P* = 2.2 × 10^−23^) and 100% reduced in GSE249279 (mean log_2_FC = −0.637; *P* = 9.8 × 10^−24^; 97% concordant across both), though individual gene effect sizes did not correlate between cohorts (Spearman ρ = −0.12, *P* = 0.16) and differed 2.7-fold in mean amplitude, indicating conserved directional suppression across cohorts with varying disease severity or stage.

Finally, resolving dermal fibroblasts into their 19 transcriptional states and seven major anatomical/functional subtypes (superficial, reticular, contractile, perivascular, adipogenic, hair follicle-associated, and mitotic fibroblasts) (as described in detail in [4]) revealed a structured spatial and lineage gradient. Transcriptional regulator downregulation was steepest in superficial and reticular fibroblasts and attenuated progressively through the contractile, and hair follicle-associated compartments toward adipogenic fibroblasts. Balanced donor resampling (six donors per group within each subtype) preserved this hierarchy, confirming that the subtype gradient reflects intrinsic compartment-specific vulnerability rather than uneven donor representation across fibroblast subsets (Fig. 1d).

### Gene-Length-Dependent Transcriptional Decline Reveals Selective Elongation Stress in Pseudosenescent SSc Fibroblasts

Because the coordinate downregulation of chromatin remodellers, histone methyltransferases, and transcriptional-elongation cofactors compromises RNA Polymerase II processivity across extended transcription units, we tested whether SSc fibroblasts exhibit gene-length-dependent transcriptional decline (GLTD), a hallmark of transcriptional stress and cellular ageing [7,8]. Across donor-level differentially expressed genes (BH q ≤ 0.05, |log_2_FC| ≥ 0.25), transcripts downregulated in SSc were substantially longer than upregulated transcripts (median union exonic length ratio <u>1.75</u> in pooled SSc versus normal donors; 2.13 within GSE249279 and 1.83 within GSE138669; Fig. 2a), with the proportion of downregulated genes rising steadily across deciles of union exonic length (Fig. 2b). Crucially, pairing length distributions with direct enumeration of unique molecular identifiers (UMIs) per cell cleanly separated progressive SSc fibrosis from localized reparative scarring. Whereas keloids exhibited no gene-level length skewing (down-to-up median length ratio 1.00) and hypertrophic scars paired a gene-level length ratio (1.59 pooled; 1.78 within GSE191067) with a nearly two-fold expansion in total per-cell transcript content (1.98-fold relative to normal skin), SSc fibroblasts combined a steep exonic length decline with unchanged or reduced per-cell UMI abundance (0.72-1.01-fold in the three core subtypes of GSE249279; Fig. 2c). Thus, rather than reflecting passive compositional dilution amid global hypertranscription, SSc exhibits an uncompensated contraction of long-gene transcription.

**Figure 2.**
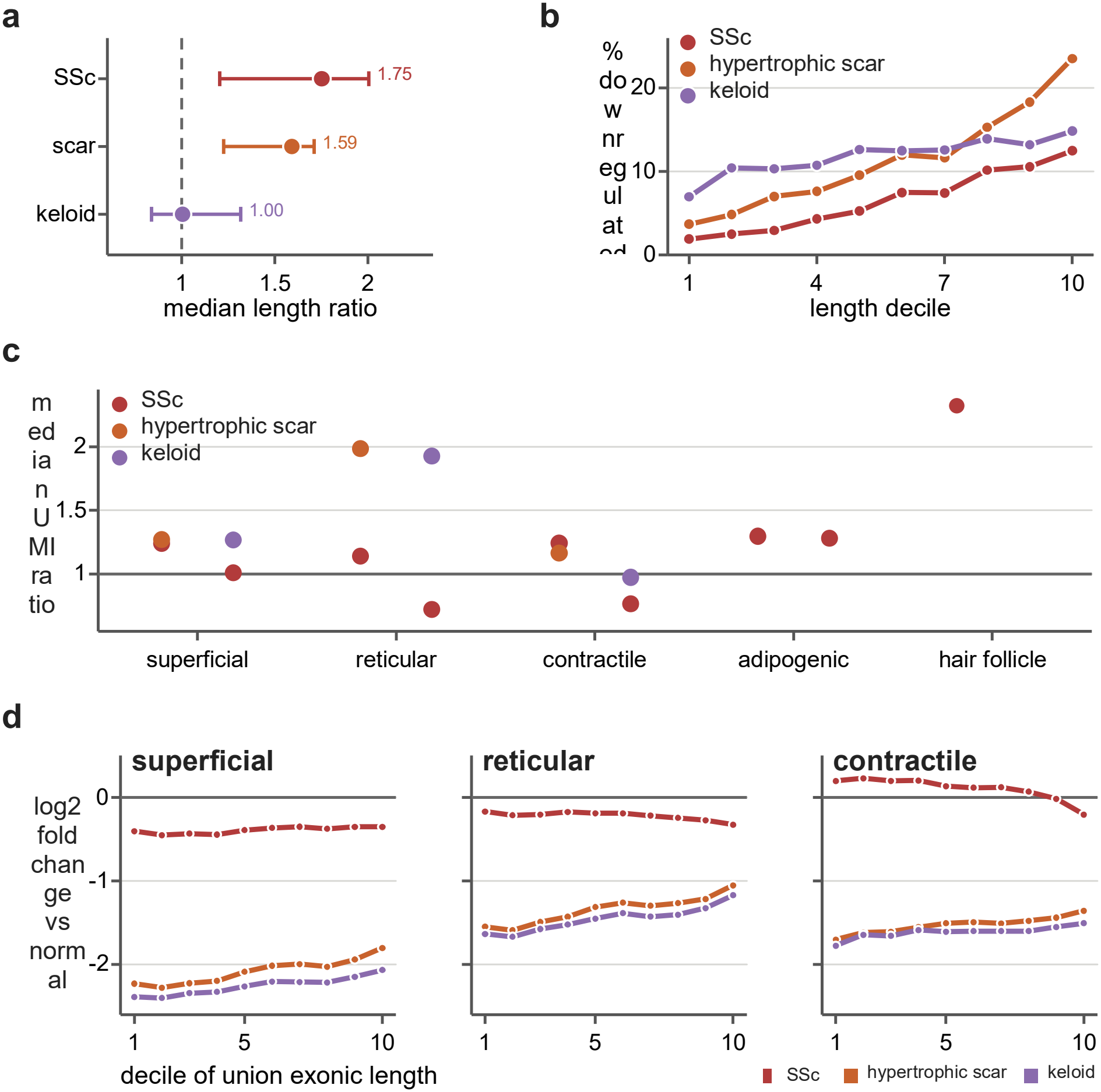
Transcriptional output contracts with gene length in SSc but not in keloid. **(a)** Ratio of median union exonic length between downregulated and upregulated genes (donor-level differential expression at Benjamini-Hochberg *q* ≤ 0.05 and |log_2_FC| ≥ 0.25), with horizontal error bars showing the 95% confidence interval across 200 donor-level bootstraps (dashed vertical line denotes unity). **(b)** Percentage of expressed genes downregulated in SSc (red), hypertrophic scar (orange), and keloid (purple) across deciles of union exonic length. **(c)** Ratio of median per-cell unique molecular identifier (UMI) counts in disease relative to dataset-matched normal skin across fibroblast subtypes; larger markers indicate P < 0.05, and the horizontal line denotes unity. SSc is plotted twice to show both SSc-containing datasets (GSE138669 and GSE249279), whereas hypertrophic scar and keloid are derived from GSE191067. **(d)** Mean log_2_FC against a unified normal reference across deciles of union exonic length in superficial, reticular, and contractile fibroblasts, computed strictly from 3′ exon-assigned UMIs so that the readout carries no intronic signal. Because hypertrophic scar and keloid rely on a cross-dataset normal comparator in this unified reference, their baseline offsets are below zero. Within-quintile intronic length controls and per-cell UMI-weighted mean transcript lengths are shown in Supplementary Figs. S3 and S4.

To rule out technical or post-transcriptional artifacts, we evaluated intron-independent length readouts, somatic DNA damage and alternative splicing. Because droplet scRNA-seq libraries capture unspliced intronic reads proportional to intron length, we first recomputed the length bias within quintiles of intronic length and confirmed that exonic length contraction persisted independently of intron span (Supplementary Fig. S3). More directly, two strictly intron-free metrics, per-cell UMI-weighted mean exonic transcript length and fold-change trajectories across deciles of union exonic length, computed exclusively from 3′ exon-assigned UMIs against a unified normal reference, demonstrated a length-dependent loss of mature long transcripts across both SSc cohorts (Fig. 2d).

To test whether endogenous oxidative DNA lesions physically obstruct RNA Polymerase II elongation along long gene bodies, we regressed SSc expression changes against target-size-adjusted per-gene somatic mutation burden from whole-exome sequencing of SSc skin fibroblasts [11]. Per-gene mutational load showed no correlation with transcriptional loss (r = −0.0002, *P* = 0.98), and oxidative C>A transversions declined across the longest deciles of transcription-unit length (from 0.400 to 0.331; Supplementary Fig. S4), arguing against template-roadblock stalling.

Finally, subject-level differential splicing analysis across five event classes in two independent TruSeq Stranded Total RNA bulk skin cohorts (GSE130955, 33 control vs. 48 SSc; GSE231692, 14 control vs. 36 SSc subjects) demonstrated significant directional concordance for skipped exons (64.9% [431/664] from GSE130955 to GSE231692, *P* = 1.3 × 10^−14^; 59.8% [295/493] reciprocally, *P* = 1.4 × 10^−5^) and mutually exclusive exons (69.2% [83/120], *P* = 3.2 × 10^−5^; 55.7% [236/424] reciprocally, *P* = 0.022), although only 3.3-4.5% of skipped-exon events reached individual significance in both cohorts, indicating a shared directional trend but not conserved splicing targets (Supplementary Fig. S5). Crucially, SSc did not recapitulate the PTBP1-depletion exon-skipping programme of replicative senescence [12]: *PTBP1* expression was unchanged in GSE130955 (+3.3%, *P* = 0.43) and reduced by 22.5% in GSE231692 (*P* = 8.8 × 10^−5^), yet 79.4% of significant skipped-exon events in GSE231692 exhibited increased exon inclusion in SSc. By contrast, retained-intron changes showed poor concordance between cohorts (45.6%, *P* = 7.9×10^−4^), largely because control samples in GSE130955 already had near-maximal intron inclusion (median 0.956 versus 0.818 in GSE231692), leaving little room for retention to increase further in SSc. Although this apparent intron loss in SSc underscores why our 3′ exon-only control (Fig. 2d) is necessary to rule out intronic read depletion as a technical artifact, global splicing defects do not account for the selective loss of long transcripts.

Having excluded dilution, intronic capture, mutational roadblocks, and senescent exon skipping, we tested which molecular regulators and genomic features govern GLTD severity across individual SSc patients. As already shown in Fig. 1c, d, numerous epigenetic and transcriptional regulators were altered in SSc in different subpopulations of fibroblasts. Crucially, downregulation within this 134-gene regulatory panel was independent of gene length (Spearman ρ = 0.015, *P* = 0.86) and remained substantially more reduced than expected against a background matched on union exonic length and baseline expression decile (median log_2_FC −0.40 against a matched null of −0.07, *P* < 0.001), establishing that the loss of these regulators was not a secondary consequence of GLTD.

Benchmarking gene sets against background sets matched simultaneously on union exonic length and baseline expression showed that group-level reductions across sixteen chromatin and transcription families, including the published 22-gene chromatin/elongation panel (median −0.344 versus matched null −0.243, empirical *P* = 0.49 in GSE249279; Methods), did not exceed length- and expression-matched expectations (all BH q ≥ 0.496; Fig. 3d). Within SSc donors in the sorted CD90+ fibroblast cohort (n = 93), however, the per-donor slope of expression against union exonic length scaled significantly with lower expression of *KMT2C* (BH q < 0.001) and nominally with *TRIM28* (q = 0.086), *SUPT6H* (q = 0.175), and *SETD2* (q = 0.234), whereas *CDK9* showed no association (r = +0.06, *P* = 0.64; Fig. 3a, b). Together, these results establish that SSc fibroblasts undergo an uncompensated contraction of mature long transcripts driven by donor-level variation in co-transcriptional chromatin maintenance rather than passive dilution, DNA template damage, or canonical senescent splicing.

**Figure 3.**
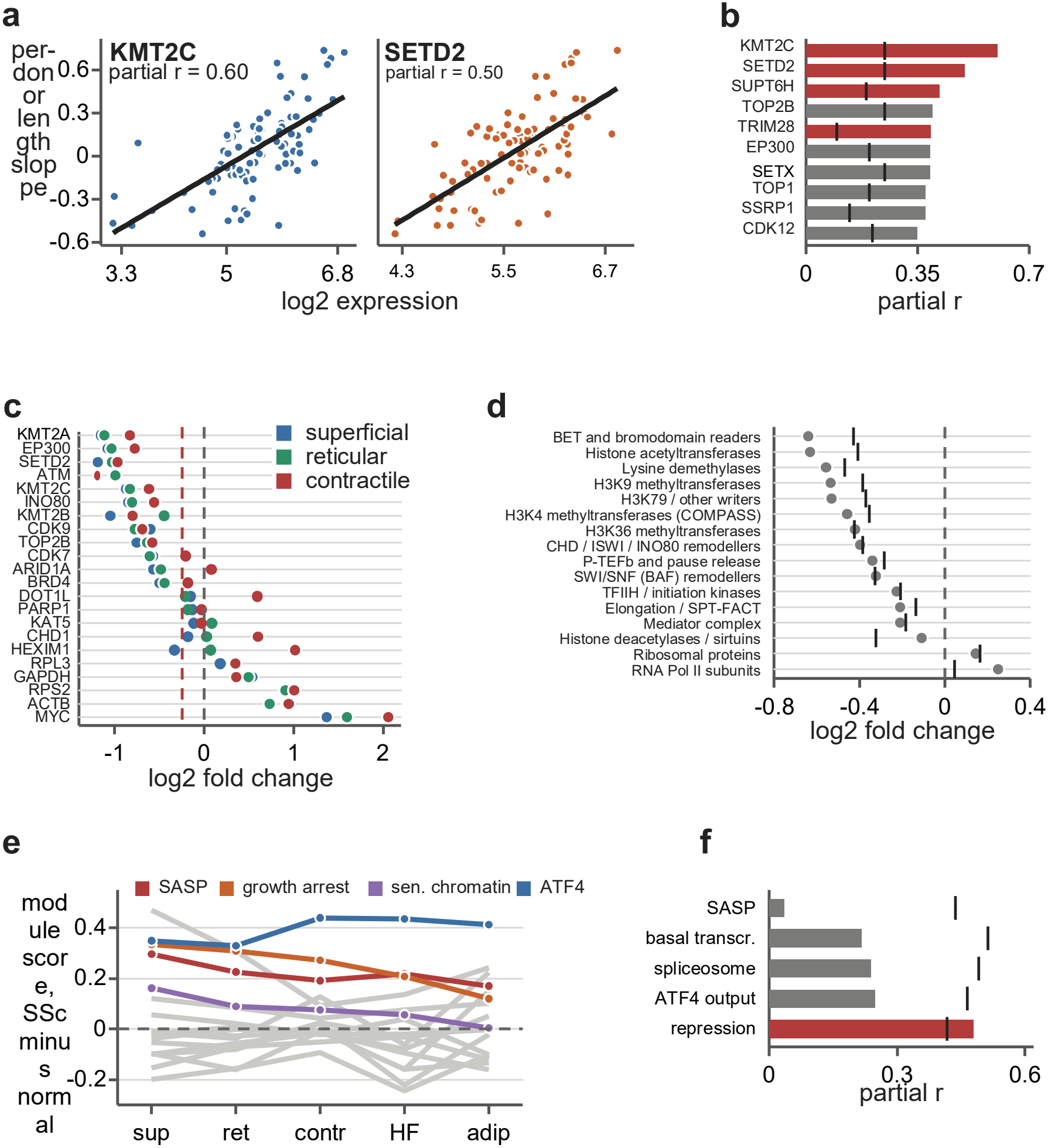
Gene-length-dependent transcriptional decline couples to *KMT2C* and HUSH-linked chromatin regulators. Unless otherwise indicated, analyses were performed in sorted CD90^+^ dermal fibroblasts from n = 93 SSc donors (GSE195452). Empirical null thresholds (vertical black tick marks in b, d, f) were derived from background genes matched by union exonic length and expression deciles. **(a)** Per-donor transcriptional length slope as a function of log2 expression for *KMT2C* and *SETD2* across 93 SSc donors; solid black lines indicate ordinary least-squares linear fits. **(b)** Partial correlations between per-donor length slope and gene expression for the top ten chromatin and transcriptional regulators relative to matched null genes (vertical black ticks); red bars highlight prioritized epigenetic and HUSH-associated factors (all 27 tested factors are shown in Supplementary Fig. S6a). **(c)** Single-cell differential expression (log2 fold change, SSc versus healthy control) of representative chromatin regulators and housekeeping controls across superficial (blue), reticular (green), and contractile (red) fibroblast subsets; vertical dashed lines indicate zero (grey) and the transcriptome-wide median across all 14,575 expressed genes (red). **(d)** Median log2 fold change across 16 chromatin and transcriptional regulator families relative to their respective length- and expression-matched background nulls (vertical black ticks); the vertical dashed line denotes zero change. **(e)** Mean module score differences (SSc minus healthy control) across fibroblast anatomical compartments: superficial (sup), reticular (ret), contractile (contr), hair-follicle-associated (HF), and adipogenic (adip); colored trajectories highlight senescence-associated programs, and grey lines represent modules without a spatial gradient. **(f)** Partial correlation of individual transcriptional programs with the per-donor length slope across the 93 SSc donors relative to expression-matched null thresholds (vertical black ticks); only the selective repression module (red) exceeds the null expectation. Associations with intrinsic genomic features, including intronic LINE-1 density, are shown in Supplementary Fig. S8.

### GLTD Scales with Intronic LINE-1 Content and HUSH Repression

Having established that SSc fibroblasts undergo an intrinsic, length-biased contraction of transcriptional output independent of template mutations or dilution, we next investigated which chromatin and transcriptional regulators govern this lesion. At the group level, *SETD2*, which deposits H3K36me3 across active gene bodies to support co-transcriptional nucleosome recovery, was markedly reduced in SSc progenitor-enriched clusters of superficial and reticular fibroblasts (β = −0.93, q < 0.001), alongside twenty-two chromatin writers, remodellers, P-TEFb elongation subunits, and DNA repair factors in GSE249279 (Fig. 3c). Although none of these group differences reached significance in GSE138669, median-of-ratios size-factor renormalization confirmed that 50 of 54 significant GSE249279 comparisons were robust to normalization (Supplementary Fig. S7). However, because chromatin regulators are themselves among the longest genes in the genome, their group-level reduction could simply reflect a downstream consequence of GLTD. Indeed, against a genome-wide median fold change of −0.244 across 14,575 expressed genes in GSE249279, the 22-gene panel (−0.344) did not exceed genes matched by length and expression decile (empirical *P* = 0.49), and across sixteen chromatin and transcription families none differed significantly from its length- and expression-matched null after multiple-testing correction (Fig. 3d). Thus, bulk or cluster-level downregulation of chromatin regulators alone cannot be interpreted as the initiating lesion.

To separate primary upstream drivers from secondary length-dependent attrition, we tested which regulators scale with the severity of long-gene loss across individual SSc patients in an independent cohort of physically sorted CD90+ dermal fibroblasts (n = 93 SSc donors, profiled at fixed cell input per library). Across donors, lower expression of *KMT2C* and *SETD2* tracked steeper long-gene decline (partial r = +0.60 and +0.50; Fig. 3a). Because any long, abundant transcript correlates artifactually with a transcriptome-derived length slope (median correlation +0.25 among length- and expression-matched genes), we benchmarked each candidate against an empirical matched-gene null: *KMT2C* (*P* < 0.005), the KRAB-ZFP corepressor *TRIM28* (*P* = 0.006), the elongation chaperone *SUPT6H* (*P* = 0.019), and *SETD2* (*P* = 0.035) all exceeded null expectations (Fig. 3b). Notably, across twenty-seven candidate factors including Pol II Ser2 kinases and R-loop resolution enzymes only *KMT2C* survived strict multiple-testing correction, whereas *CDK9* showed no relationship with the donor length slope (Supplementary Fig. S6a), arguing against a generalized P-TEFb/Ser2 phosphorylation failure.

We next asked which intrinsic genomic features render a locus vulnerable to transcriptional loss in SSc, annotating every expressed gene for R-loop density, orientation-specific intronic LINE-1 (L1) content, super-enhancer breadth, GC content, and GC skew, and testing each feature against SSc expression fold-change after adjusting for exonic length, baseline expression, intron length, and base composition in both cohorts (Supplementary Fig. S8). Strikingly, classic hallmarks of high-output transcription and topological strain did not confer vulnerability: GC-rich, R-loop-prone, and super-enhancer-driven genes were actively spared, with the top decile of R-loop density showing a median fold change of +0.043 versus −0.121 for matched null genes, and the top quintile of super-enhancer breadth retaining 0.25 log_2_ greater output than the bottom quintile even within the longest third of genes (*P* = 4.6 × 10^−27^). Furthermore, GC skew, which governs co-transcriptional R-loop formation independently of empirical R-loop maps, showed no predictive value in either cohort, ruling out R-loop-mediated stalling as the primary mechanism. Intronic LINE-1 density showed the exact opposite behavior: genes in the top decile of intronic L1 content dropped to −0.461 versus −0.299 for matched null genes, maintaining a significant negative partial correlation after base-composition adjustment in both cohorts and persisting within the longest third of genes demonstrating that L1-associated repression tracks retroelement density and not gene length.

Finally, linking these locus-level features to cellular state revealed that while secretory SASP, growth-arrest, and senescence-associated chromatin modules followed the same superficial-to-adipogenic fibroblast subtype gradient as GLTD (unlike ATF4 or housekeeping modules; Fig. 3e), donor-level variation in the 93 sorted SSc cohorts coupled specifically to the HUSH heterochromatin repression complex (*TRIM28* and *MPHOSPH8*/MPP8, whose primary genomic substrate is intronic LINE-1; partial r = 0.48, empirical *P* = 0.018 against expression-matched null) rather than to SASP (*P* = 0.92), ATF4 output (*P* = 0.47), or negative controls (Fig. 3f). Taken together, these four convergent findings redefine the mechanism of GLTD in SSc: long-gene transcriptional loss in SSc is selectively concentrated at intronic LINE-1-rich transcription units and scales directly with erosion of the HUSH/*TRIM28*/MPP8 heterochromatin surveillance machinery.

### Progenitor-Enriched Universal Multipotent Fibroblasts Anchor the Dermal Lineage Hierarchy and Bear the Greatest Transcriptional Disruption in SSc

Our previous somatic mutation modelling in SSc skin revealed that oxidative mutations are carried by clonally expanded dermal fibroblast populations arising from single ancestral cells [11]. Because chromatin regulators (such as *SETD2* and *KM2C*) safeguard genome integrity [13], the co-transcriptional and heterochromatin defects identified above could originate within the long-lived progenitor compartment that sustains and replenishes differentiated dermal fibroblasts. Because no single consensus marker defines human dermal fibroblast progenitors, we integrated two orthogonal frameworks across 28,021 single cells: the universal fibroblast transcriptional signature of Buechler et al. [14] (the within-cell expression ratio of ten universal markers - *PI16*, *COL15A1*, *DPT*, *SCARA5*, *CD34*, *PCOLCE2*, *SEMA3C*, *MFAP5*, *IGFBP6*, and *CLEC3B* - to ten myofibroblast markers) and CytoTRACE 2, a deep-learning measure of absolute developmental potency [15]. The two metrics ordered individual cells concordantly (median within-library Spearman ρ = 0.551; Supplementary Fig. S9), and cells falling within the top tercile of both axes within each donor (4,861 cells, hereafter termed universal multipotent fibroblasts, or UMF) localized predominantly to the reticular and superficial compartments (Fig. 4a). In normal skin, UMF exhibited a distinct baseline transcriptional profile compared with donor-matched non-UMF fibroblasts - characterized by predominantly lower transcript abundance (1,236 genes downregulated versus 336 upregulated; Fig. 4b), enrichment of Extracellular Matrix Organization, Elastic Fibre Formation, and the Complement Cascade, and suppression of G-Protein-Coupled Receptor Signalling and TNF-α/NF-κB inflammatory pathways (Fig. 4c). In SSc, however, this homeostatic restraint was disrupted and SSc UMF upregulated both profibrotic Extracellular Matrix/Epithelial-Mesenchymal Transition programmes and TNF-α/NF-κB inflammatory signalling relative to healthy UMF (Fig. 4d).

**Figure 4.**
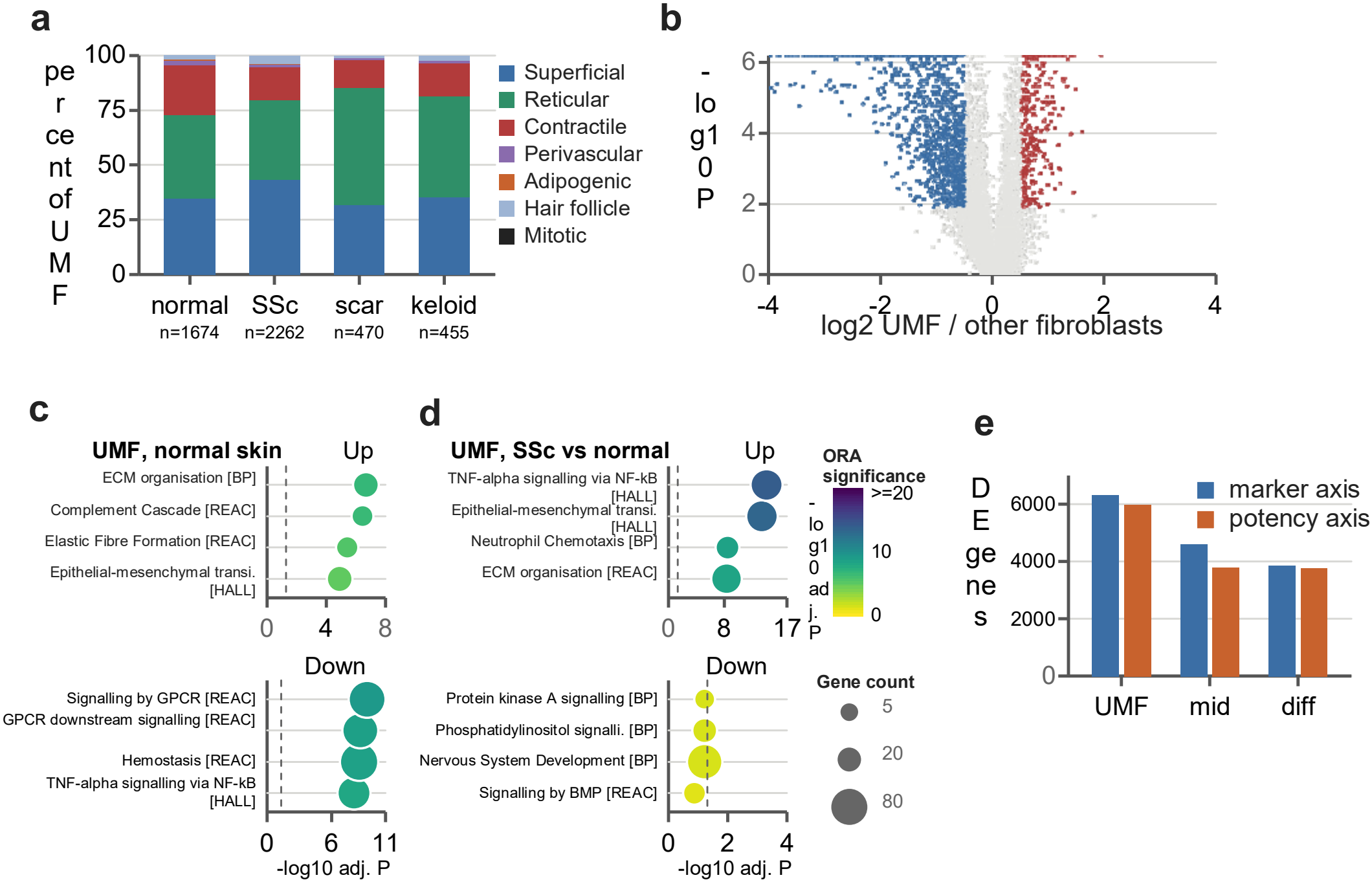
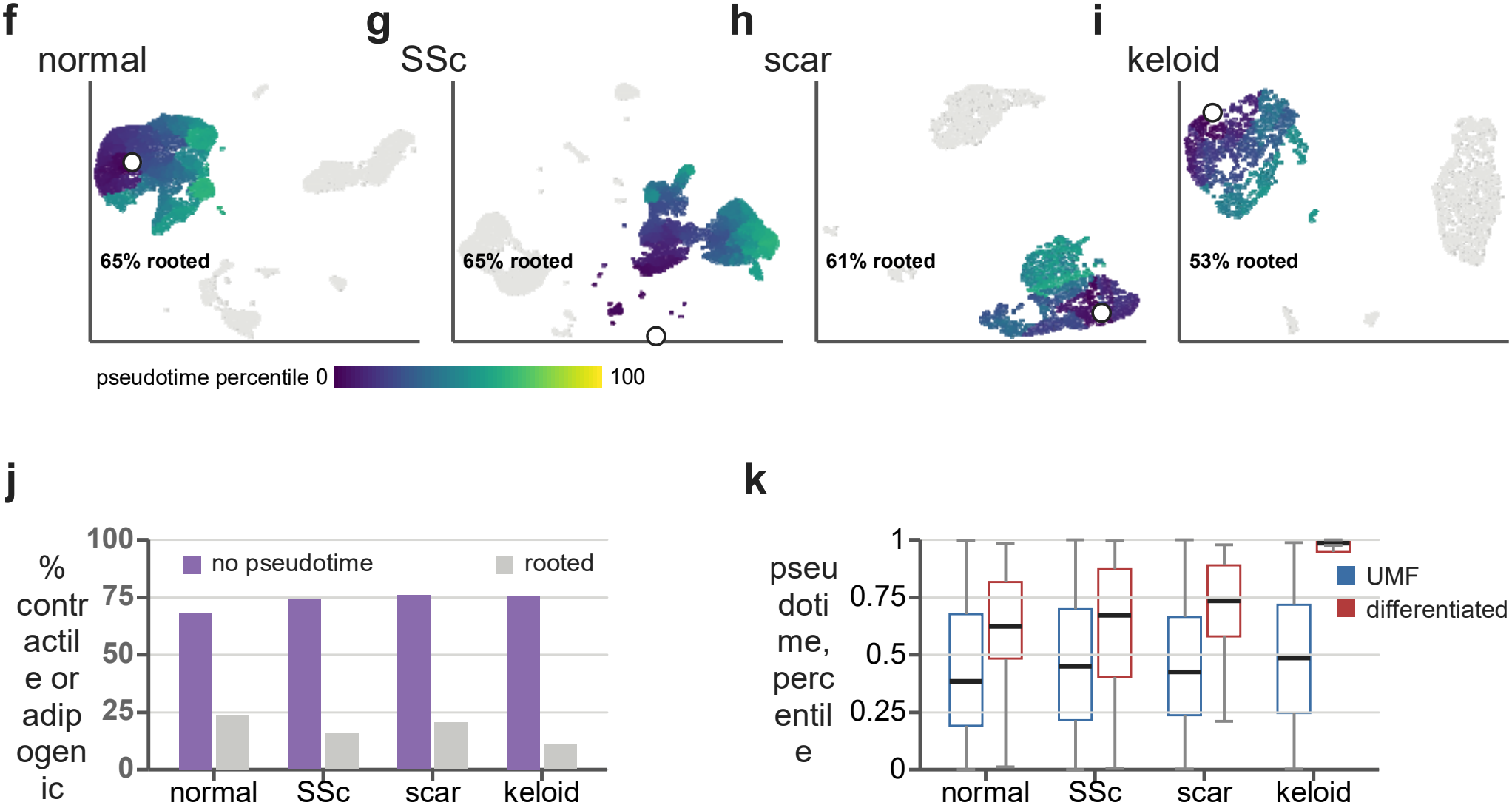
Universal multipotent fibroblasts (UMF) represent a conserved progenitor-like state that undergoes inflammatory activation in SSc. UMF are defined as the 4,861 of 28,021 dermal fibroblasts ranked simultaneously in the top intra-donor tercile for both the marker ratio [14] and CytoTRACE 2 potency score. (a) Fibroblast subtype composition of UMF across normal skin (n = 1,674), SSc (n = 2,262), hypertrophic scar (n = 470), and keloid (n = 455). (b) Donor-level pseudobulk differential expression comparing UMF against all remaining fibroblasts within the same donor in normal skin (n = 28 donors; two-sided Wilcoxon signed-rank test); colored points indicate significant genes (q < 0.05 and |log_2_FC| >= 0.5; 336 upregulated in red, 1,236 downregulated in blue). **(c)** Over-representation analysis (ORA) of pathways enriched among genes upregulated and downregulated in normal-skin UMF after excluding the 20 axis-defining marker genes. **(d)** ORA of pathways enriched among differentially expressed genes (|log_2_FC| >= 1) in UMF from SSc versus matched normal skin in GSE249279 (n = 21 SSc versus n = 10 control donors). In c and d, dot position and color denote -log10 adjusted *P* value, dot size reflects gene overlap count, and vertical dashed lines mark *q* = 0.05. **(e)** Number of differentially expressed genes between SSc and normal donors (GSE249279) across donor-matched terciles (UMF, intermediate [mid], and differentiated [diff]) along the transcriptomic marker axis (blue, [14]) and CytoTRACE 2 potency axis (orange). **(f-i)** Donor-corrected Monocle 3 pseudotime trajectories (400 cells per library) for normal skin **(f)**, SSc **(g)**, hypertrophic scar **(h)**, and keloid **(i)**, rooted at the cell with the highest CytoTRACE 2 score (white circle); color scales with pseudotime, light grey denotes disconnected components lacking a continuous path from the root, and percentages indicate the fraction of rooted cells. **(j)** Percentage of contractile or adipogenic fibroblasts among disconnected cells lacking pseudotime (purple) versus rooted cells (grey) across conditions. **(k)** Pseudotime percentile rank of consensus universal multipotent fibroblasts (UMF) versus consensus differentiated fibroblasts per condition (discordant cells are included in ranking but omitted from display). Boxes show median and interquartile range (IQR), whiskers denote the 5th to 95th percentiles. UMF precede differentiated cells across all testable conditions (median raw pseudotime 9.61 vs. 14.14 in normal, *P* = 9.4 × 10⁻²³; 10.38 vs.

Crucially, transcriptional disruption in SSc was concentrated most heavily within the UMF compartment itself. Because strata were defined as within-donor terciles - ensuring identical cell counts, donor composition, and statistical power across differentiation tiers - we could directly compare disease burden across the lineage hierarchy. In GSE249279 (21 SSc versus 10 healthy donors), the number of differentially expressed genes declined monotonically from the universal/high-potency stratum to the differentiated stratum along both independent axes, dropping from 6,309 to 3,836 genes on the universal-marker axis and from 5,980 to 3,768 genes on the CytoTRACE 2 potency axis (Fig. 4e). (In GSE138669, no gene reached FDR < 0.05 in any stratum, with a minimum q of 0.105, rendering that cohort uninformative for stratum-level comparisons.) Thus, even across two definitions that share only half of their top-tercile cells, the progenitor-enriched UMF compartment consistently suffers approximately 1.6-fold greater transcriptional perturbation than differentiated myofibroblasts.

To verify whether UMF are at the apex of the dermal fibroblast differentiation hierarchy and whether this architecture is perturbed in disease, we reconstructed pseudotime trajectories using Monocle 3 rooted at the cell with maximal CytoTRACE 2 potency [16]. In normal skin, hypertrophic scar, and keloid, the highest-potency root cell resided squarely within the UMF compartment, whereas in SSc the maximal-potency cell shifted into the middle tercile of the universal-marker axis - indicating partial uncoupling of developmental potency from canonical universal marker identity in disease (Fig. 4f-i). Within the primary connected trajectory component (which encompassed 65.0% of cells in both normal skin and SSc, and 53.3% in keloid, while excluding terminally differentiated contractile and adipogenic cells that had diverged transcriptionally from the parent lineage; Fig. 4j and Supplementary Figs. S11 and S12), UMF preceded differentiated fibroblasts in every condition, though the pseudotime span separating UMF from differentiated states compressed from 4.5 units in normal skin to 2.7 units in SSc (Fig. 4k). Because total trajectory path length tracked library count per arm rather than diagnosis (Spearman ρ = +0.576, *P* = 0.0195; Supplementary Fig. S11), we evaluated directional dynamics independently using the dynamical RNA velocity model of scVelo [17,18]. Although local velocity fields were highly coherent across neighbouring cells (median neighbour agreement 0.74 in normal skin to 0.91 in keloid), neither normal skin nor SSc exhibited net directional velocity flow along the pseudotime or potency axis in steady-state adult skin (Supplementary Fig. S13). Collectively, these analyses establish that UMF represent the apical precursor compartment of human dermis defined robustly by hierarchical position.

### Chromatin Dysregulation and Pseudosenescence Occupy Opposite Poles of the SSc Fibroblast Differentiation Hierarchy

We next mapped the two defining molecular abnormalities of SSc fibroblasts, chromatin regulatory depletion with gene-length-dependent transcriptional decline (GLTD), and the stress-adapted pseudosenescent programme, across the differentiation continuum to determine whether they co-segregate or occupy distinct cellular states. To ensure that module comparisons were strictly independent of transcript-length bias, every chromatin module was computed as a within-cell expression ratio relative to an external control gene set matched simultaneously on union exonic length and baseline expression, cancelling any passive attenuation driven by transcript length.

Evaluating UMF versus consensus differentiated fibroblasts (myofibroblasts) within the same donors revealed that the chromatin and transcriptional-elongation lesions are restricted to the UMF pole. In GSE249279, the core eighteen-gene chromatin regulator panel was reduced by 0.29 log_2_ units in SSc universal fibroblasts (q = 0.001) yet completely unchanged in differentiated fibroblasts from the exact same donors (−0.01 log_2_ units, q = 0.687). Chromatin writers and readers exhibited the identical spatial restriction, declining significantly at the universal progenitor pole (q = 0.014 and q = 0.016) with no detectable loss in differentiated myofibroblasts (Fig. 5b). UMI-weighted mean transcript length followed the same pattern, falling by 0.25 log_2_ units in universal progenitors (q < 0.001) compared with a non-significant 0.18 log_2_ shift in differentiated cells (q = 0.103). Direct within-donor contrasts between each patient’s universal and differentiated compartments confirmed that SSc depletion was significantly steeper in progenitors for transcript length (q = 0.0082), chromatin remodellers (q = 0.013), cofactors (q = 0.027), chromatin readers, and the global chromatin-regulator universe (both q = 0.043), with the core eighteen-gene panel and chromatin writers showing borderline progenitor enrichment (q = 0.062 and q = 0.061; Fig. 5d). Consistent directional divergence between progenitors and differentiated cells was also evident in GSE138669 for chromatin readers (*P* = 0.0027) and the global chromatin universe (*P* = 0.019). Thus, within individual SSc patients, chromatin regulatory depletion and long-gene transcriptional decline are confined to the progenitor pool and absent from terminally differentiated myofibroblasts.

**Figure 5.**
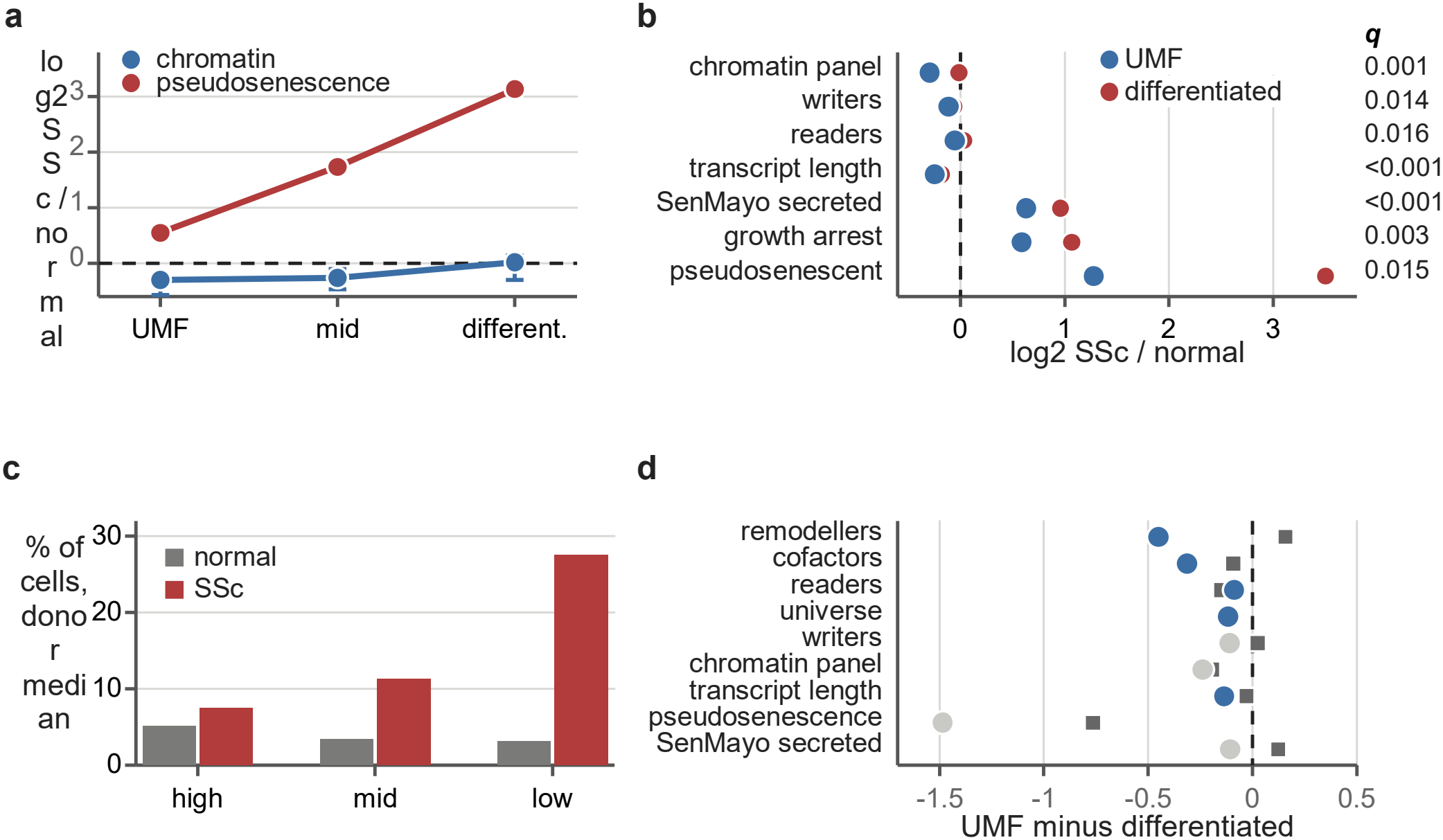
Chromatin depletion and pseudosenescence occupy opposite poles of the dermal fibroblast differentiation hierarchy. Unless otherwise indicated, analyses were restricted to consensus progenitor (UMF) and differentiated fibroblasts across 74 scRNA-seq libraries, defined respectively as the 4,861 of 28,021 cells ranked in the top intra-donor tercile (UMF) and the 6,185 cells ranked in the bottom tercile (differentiated) by both the Buechler marker ratio and CytoTRACE 2 potency score. Every module score is expressed as a within-cell ratio relative to a length- and expression-matched background gene set, normalizing simultaneously for library size and transcript length. (a) Divergence of chromatin regulator depletion (blue; Fig. 3 regulator panel) and pseudosenescence enrichment (red; cells meeting at least three of four senescence criteria) between SSc and normal skin (log2 SSc / normal) across differentiation strata (UMF, intermediate [mid], and differentiated [different.]); error bars denote 95% donor-level bootstrap confidence intervals. (b) Donor-level differential expression (log2 SSc / normal) within UMF (blue) and differentiated (red) poles in GSE249279 (n = 21 SSc versus n = 10 normal donors); Benjamini-Hochberg q values comparing the two poles are shown on the right. (c) Donor-median percentage of pseudosenescent fibroblasts (harboring at least three of four senescence components, each thresholded at the 75th percentile of dataset-matched normal skin) in normal skin (grey) versus SSc (red) across CytoTRACE 2 potency terciles (high, mid, low). (d) Intra-donor gradient (log2 ratio of UMF minus differentiated consensus strata) across chromatin regulator families, transcript length, and senescence programs; large circles indicate GSE249279 (blue where q < 0.05, light grey otherwise) and small dark grey squares indicate GSE138669. Independence of the four senescence components in normal skin is shown in Supplementary Fig. S10.

To test whether the senescence-like programme follows the same progenitor distribution or emerges along a distinct trajectory, we scored four functional modules in every single cell against the 75th percentile of dataset-matched normal skin: the secreted, transmembrane, and intracellular arms of the SenMayo senescence signature [4,19] alongside a ten-gene growth-arrest module, classifying cells exceeding threshold in at least three of the four dimensions as pseudosenescent. In normal skin, the four modules behaved as nearly independent transcriptional axes (Supplementary Fig. S10), confirming that individual cells can acquire isolated stress features without engaging the composite pseudosenescent state. Applying this stringent multi-axis definition doubled the overall prevalence of pseudosenescent fibroblasts in SSc compared with healthy skin (13.1% versus 6.6%). Crucially, however, across developmental potency terciles in GSE249279, the SSc excess expanded sharply from the progenitor pole toward the differentiated pole - rising from a modest enrichment in universal progenitors (7.5% versus 5.2%) to a nearly nine-fold excess in differentiated fibroblasts (27.6% versus 3.1%; Fig. 5c). Direct within-donor comparison between each patient’s progenitor and differentiated extremes confirmed significant enrichment of the composite pseudosenescent state at the differentiated pole in both GSE249279 (*P* = 0.0014) and GSE138669 (*P* = 0.0027) - making this spatial polarization the sole compartment contrast reaching independent significance across both SSc cohorts. Notably, because the SenMayo secreted arm alone exhibited no differentiation gradient (q = 0.256 in UMF), the enrichment of composite pseudosenescence in differentiated fibroblasts is driven specifically by the accumulation of growth-arrest and intracellular stress components as cells exit the progenitor state (Fig. 5a).

Together, these findings uncover a striking spatial and hierarchical polarity within the SSc dermis whereby there is a depletion of chromatin regulators that appears to be gene-length-dependent within UMF progenitor cells which is undetectable in differentiated cells in the same patients. In parallel, there is a reciprocal change in the composite pseudosenescent state that is only mildly elevated in progenitors and expands nearly four-fold as fibroblasts differentiate. This conceptual compartment-level architecture carries immediate mechanistic implications related to disease pathogenesis. Because chromatin regulator loss and long-gene transcriptional contraction are already established in the least differentiated progenitor reservoir, they cannot arise merely as secondary byproducts of terminal myofibroblast activation or end-stage senescence. Instead, our data support a sequential model in which early chromatin and transcriptional dysregulation within self-renewing progenitors destabilizes lineage progression and primes progeny cells to enter a stress-adapted, growth-arrested pseudosenescent state upon differentiation - or, at minimum, establishes that progenitor chromatin injury and differentiated pseudosenescence represent distinct, hierarchically ordered stages of the SSc stromal lesion that require longitudinal tracking and direct epigenomic profiling to resolve causally.

## Discussion

The principal finding of this study is that systemic sclerosis (SSc) is characterized by a spatial and hierarchical separation of cellular pathology along the dermal fibroblast lineage. We have identified distinct fibroblast differentiation states characterized by reduced chromatin-regulator expression and GLTD that are concentrated at the apical progenitor UMF pole and become undetectable in differentiated myofibroblasts from the same patient. Conversely, the composite pseudosenescent programme (combining growth-arrest and intracellular stress modules without canonical proliferative arrest) increases toward the differentiated myofibroblast pole across both independent SSc cohorts.

Because a lesion already established in the least differentiated precursor pool cannot have arisen as a downstream consequence of a state confined to terminally differentiated cells, these findings localize the chromatin and elongation abnormalities to the progenitor compartment.

This compartment-resolved architecture reframes existing models of epigenetic dysregulation in SSc. Previous studies have largely emphasized gain-of-function repressive lesions in bulk skin or cultured myofibroblasts, such as promoter hypermethylation-mediated *FLI1* silencing [20] and *HDAC7* upregulation [21]. Although group-level reductions in chromatin and transcription factor families in fibroblast scRNA-seq merely reflect baseline transcript length and expression properties, our strategy of enriching our analysis within sorted CD90^+^ SSc fibroblasts further highlights the importance of reduced chromatin modifiers *KMT2C*, *TRIM28*, *SUPT6H*, and *SETD2* expression in this conceptual paradigm. Furthermore, pairing absolute UMI counts with transcript-length distributions separates progressive SSc fibrosis from localized wound-healing responses: keloids lack any length skew, and hypertrophic scars offset their length bias by nearly doubling total per-cell RNA content, whereas SSc fibroblasts combine steep long-gene loss with unchanged or reduced global transcriptional output.

Systematic exclusion of competing mechanisms narrows the origin of this uncompensated contraction to intrinsic chromatin and elongation control rather than DNA template damage or post-transcriptional processing. Specifically, intact splicing patterns, normal total RNA scaling, and the absence of somatic mutation or oxidative lesion enrichment across long transcription units rule out passive dilution, *PTBP1*-driven exon skipping, and physical stalling of RNA Polymerase II at damaged DNA. Similarly, the sparing of GC-rich, R-loop-prone, and super-enhancer-driven genes, alongside the lack of *CDK9* association, argues against generalized P-TEFb failure or torsional stalling. Instead, transcriptional loss concentrates in genes enriched for intronic LINE-1 elements and couples specifically to the HUSH heterochromatin surveillance module (*TRIM28* and *MPHOSPH8/MPP8*) rather than to SASP or *ATF4* activity. Because the HUSH complex recruits *SETDB1* to deposit H3K9me3 and silence intronic retroelements [22–24], donor-level variation in HUSH-mediated intronic surveillance, paired with impaired co-transcriptional chromatin maintenance (*KMT2C*, *SUPT6H*, *SETD2*), provides a direct mechanistic basis for why LINE-1-dense long genes lose output while GC-rich, LINE-1-poor super-enhancer genes remain protected.

These findings also clarify the relationship between progenitor state, chronic inflammation, and therapeutic resistance in SSc. In healthy dermis, UMF exhibit lower expression of TNF-α/NF-κB pathway transcripts than non-UMF fibroblasts of the same donor; in SSc, UMF upregulate TNF-α/NF-κB and Epithelial-Mesenchymal Transition programmes relative to healthy UMF. Persistent TNF-α exposure can establish durable NF-κB-driven chromatin priming in stromal cells [25], while variation in MPP8 availability - which is shared between canonical HUSH and the IRF2-recruited, ISG-repressing HUSH2 complex, together with senescence-associated LINE-1 nucleic-acid signalling provides a cell-intrinsic mechanism linking chromatin dysregulation to sustained interferon and inflammatory tone [10,26]. A reciprocal circuit between progenitor chromatin dysregulation, retroelement/ISG derepression, and downstream pseudosenescent survival helps explain why conventional immunosuppression fails to reverse established dermal fibrosis and why clinical skin improvement following myeloablative autologous haematopoietic stem-cell transplantation [27] can still leave behind mutated, stress-adapted dermal fibroblast clones capable of driving relapse.

Several limitations of this study warrant consideration. First, integration of public single-cell cohorts introduces technical and clinical heterogeneity; notably, while the differentiation gradient of composite pseudosenescence replicated significantly in both SSc cohorts, the progenitor-restricted chromatin deficit, GLTD, and within-donor stratum contrasts were robust in GSE249279 and the sorted CD90^+^ cohort but attenuated or absent in GSE138669, likely reflecting differences in disease stage, sampling depth, or cohort composition. Second, CytoTRACE 2 potency scores and Monocle 3 pseudotime trajectories infer hierarchical position from transcriptional similarity which may not reflect actual developmental descendance [17,18]. Finally, because all single-cell measurements are concurrent and cross-sectional, longitudinal sampling and targeted perturbation of *KMT2C*, *SETD2*, and HUSH/MPP8 in primary human UMF will be required to establish causal directionality between progenitor chromatin loss, retroelement containment, and downstream myofibroblast pseudosenescence.

## Methods

### Datasets

Integrated single-cell atlas. Five public droplet scRNA-seq datasets of human skin were integrated: GSE130973 (5 normal samples, 5 donors), GSE138669 (10 normal and 12 SSc samples, 22 donors), GSE163973 (3 keloid and 3 hypertrophic scar samples, 6 donors), GSE191067 (3 normal, 3 keloid, and 3 hypertrophic scar samples, 9 donors), and GSE249279 (11 normal and 25 SSc samples from 31 donors, as several donors contributed more than one sample). Together, these datasets comprise 78 samples from 73 unique donors, yielding 367,534 cells and 149,032 annotated dermal fibroblasts. By diagnosis, the 73 donors comprise 33 SSc (12 in GSE138669 and 21 in GSE249279), 28 normal (5, 10, 3, and 10 in GSE130973, GSE138669, GSE191067, and GSE249279, respectively), 6 hypertrophic scar, and 6 keloid donors. Only GSE138669, GSE249279, and GSE191067 contain a normal arm alongside a disease arm and therefore support within-dataset case-control comparison; GSE163973 lacks a normal arm and contrasts drawn from it are confounded with dataset of origin.

Chemistry and depth control. GSE249279 mixes 10x Genomics 3′ v2 and v3 chemistries, and the 15 v2 samples (GSM7932790 to GSM7932804) correspond to the Pittsburgh SSc samples, so chemistry is confounded with disease inside that dataset and a within-dataset contrast does not remove it. Three design features control for this confound: independent replication in GSE138669, which mixes 10x v1 and v2 chemistries under a different allocation; the use of within-cell ratios to length- and expression-matched control gene sets, which cancel depth- and length-driven chemistry effects inside each cell; and within-disease donor-level dose-response analyses in the sorted fibroblast cohort, where every library is a fixed 384 cells. Depth matching was applied wherever a score tracks library depth.

Sorted fibroblast cohort. GSE195452 comprises FACS-sorted CD90+ dermal fibroblasts profiled at a fixed input of 384 cells per library. Libraries with fewer than 50,000 counts were dropped (4 of 341), and one library - the deepest - was kept per donor, giving 93 SSc and 54 control donors. Because cell number per library is fixed by the sort, this cohort provides the within-disease dose-response analyses.

Bulk cohorts and alternative splicing. Two TruSeq Stranded Total RNA bulk skin cohorts were evaluated for exon-intron partitioning and subject-level alternative splicing: GSE130955 (33 healthy control and 48 unique SSc subjects across 58 skin biopsies, retaining one baseline biopsy per subject for splicing and *PTBP1* analyses) and GSE231692 (14 healthy controls and 36 Day 1 baseline SSc subjects across 19 placebo and 17 tocilizumab baseline libraries, selected from 76 total libraries across 37 SSc subjects to eliminate longitudinal pseudoreplication). Comparing the 19 placebo-baseline and 17 tocilizumab-baseline libraries yielded zero significant splicing differences across all five event classes, confirming baseline equivalence before pooling. Cohort admissibility for intron-dependent readouts was gated on the intronic read fraction: GSE130955 passed (median 0.529 in controls versus 0.528 in SSc), whereas GSE231692 showed depleted intronic coverage (median 0.082 in SSc versus 0.091 in controls, with an SSc floor of 0.018), so intron-partitioned readouts are reported from GSE130955 only. Alternative splicing across skipped exons (SE), retained introns (RI), mutually exclusive exons (MXE), and alternative 3′ and 5′ splice sites (A3SS, A5SS) was quantified with rMATS (requiring a minimum of 10 junction reads per event and at least 75% subject coverage per arm, excluding zero-variance events prior to Benjamini-Hochberg correction). Cross-cohort replication was evaluated by coordinate-matched sign concordance across events significant in the discovery cohort (FDR ≤ 0.05) and testable in the validation cohort. *PTBP1* transcript abundance (counts per million, CPM) was compared between healthy controls and SSc baseline subjects in both bulk cohorts.

Somatic mutation. Whole-exome sequences of lesional skin and cultured dermal fibroblasts with autologous buccal DNA as the germline reference were obtained from our companion study [11].

Annotation. Union exonic length, gene span, and intronic length were obtained from UCSC refGene hg38 (28,278 symbols); LINE-1 content from RepeatMasker hg38, scored separately for elements in the same and the opposite orientation to the gene; R-loop score density and level-6 zone coverage from R-loopBase V2 human; and super-enhancer breadth as the number of dbSUPER tissues with a super-enhancer within 50 kb of the transcription start site (99 tissues). Super-enhancer distances were computed entirely in hg19 - using hg19 refGene transcription start sites against the hg19 dbSUPER intervals - and only the resulting per-symbol tissue count was joined to the GRCh38 expression table by gene symbol, so no liftover enters the analysis and no hg19 interval is ever compared with an hg38 coordinate. All other annotations is hg38. GC content and GC skew were computed from the hg38 reference over the gene body and over merged introns.

### Unit of analysis and differential expression

Fibroblasts were assigned to seven subtypes (superficial, reticular, contractile, perivascular, adipogenic, hair-follicle-associated, and mitotic) as previously described [4]. All single-cell differential expression is donor-level. Counts were summed within donor and subtype, and one profile per donor was taken as the unweighted mean of its superficial, reticular, and contractile units, so that a shift in cell composition does not enter the expression estimate. Genes were kept when detected in at least 25% of donors in one arm. Groups were compared by Welch t-test on donor values with Benjamini-Hochberg correction, except where a paired design was available, in which case the comparison is a Wilcoxon signed-rank test on within-donor log_2_ ratios. SSc was compared with the normal donors of the two datasets that also contain SSc donors (33 against 20); scar and keloid were compared with all 28 normal donors, and separately with the normal donors of GSE191067. Over-representation used the hypergeometric test against the tested-gene background of the same comparison, across GO Biological Process 2023, Reactome 2024, and MSigDB Hallmark 2020, with one Benjamini-Hochberg correction across all sources.

### Gene length and transcript length

Genes were classified as upregulated or downregulated at Benjamini-Hochberg q ≤ 0.05 and |log_2_FC| ≥ 0.25, and the ratio of median union exonic length of downregulated to upregulated genes was taken as the length statistic. Uncertainty came from 1,000 donor bootstraps in which differential expression was repeated inside each resample. Because single-cell libraries include intronic reads, the same statistic was recomputed within quintiles of intronic length, and two intron-free measures were used alongside it: the UMI-weighted mean transcript length per cell, summarised per donor within dataset, and transcript-level fold changes from 3′ transcript-assigned UMIs. Per-cell transcript content was quantified by direct enumeration of unique molecular identifiers (UMIs).

### Gene panels and modules

Four fixed gene sets recur in the Results and are listed in full in Supplementary Table S1. The 134-gene transcriptional regulator panel is the intersection of donor-level SSc-downregulated genes with GO:0006355 (regulation of DNA-templated transcription; 134 of 1,761 annotated genes in the tested background, enrichment q = 1.7 × 10^−3^), grouped by annotated function into HOX and body-axis patterning factors, chromatin remodellers, writers and cofactors, and cell-cycle, DNA-structure, and transcription factors. Two curated a priori chromatin and transcriptional-elongation panels were carried forward as fixed sets and never re-derived from the test datasets: a 22-gene panel (*ACTB*, *ARID1A*, *ATM*, *BRD4*, *CDK7*, *CDK9*, *CHD1*, *DOT1L*, *EP300*, *GAPDH*, *HEXIM1*, *INO80*, *KAT5*, *KMT2A*, *KMT2B*, *KMT2C*, *MYC*, *PARP1*, *RPL3*, *RPS2*, *SETD2*, and *TOP2B*) evaluated in group-level differential expression and length- and expression-matched null calibration (median −0.344 against a matched null of −0.243, empirical *P* = 0.49 in GSE249279), and an 18-gene panel (*ARID1A*, *BRD4*, *CDK7*, *CDK9*, *CHD1*, *DOT1L*, *EP300*, *HEXIM1*, *INO80*, *KAT5*, *KMT2A*, *KMT2B*, *KMT2C*, *MPHOSPH8*, *SETD2*, *SSRP1*, *SUPT6H*, and *TRIM28*) used for compartment-level scoring. The two panels share fourteen core chromatin and elongation regulators; relative to the 22-gene panel, the 18-gene panel omits its four housekeeping anchors (*ACTB*, *GAPDH*, *RPL3*, *RPS2*), the hypertranscription marker *MYC*, the DNA-repair factors *ATM* and *PARP1*, and the topoisomerase *TOP2B*, while incorporating the elongation chaperone *SUPT6H*, the FACT subunit *SSRP1*, and the HUSH-complex repressors *MPHOSPH8* and *TRIM28*. The ten-gene growth-arrest module comprises *CDKN1A*, *CDKN2A*, *CDKN2B*, *CDKN1B*, *TP53*, *RB1*, *GLB1*, *SERPINE1*, *TP53BP1*, and *E2F1*. Sixteen chromatin and transcription families, defined by gene symbol, are listed in the Figure 3 source workbook.

### Module scoring

Every gene module is reported as a within-cell ratio to its own control set, which cancels library size and transcript length simultaneously. Genes were binned into ten deciles of log10 union exonic length crossed with ten deciles of expression rank; the control set was drawn without replacement from the same strata in the same proportions, excluding all module genes, at a multiplier of min(20, 3,000 / module size). Gene sets were tested against a length- and expression-matched null built by redrawing from the same strata 1,000 to 4,000 times, with a two-sided empirical *P* from the position of the observed median. The composite pseudosenescence call combines four components - the secreted, transmembrane, and intracellular arms of SenMayo [19] and the ten-gene growth-arrest module - each thresholded at the 75th percentile of the same dataset’s normal-skin cells; a cell is pseudosenescent when at least three of four are above threshold.

### Developmental potency and the universal fibroblast compartment

Developmental potency was scored with CytoTRACE 2 [15] per library, never on a pooled matrix, on up to 400 cells per library. Because the score tracks sequencing depth, every library was also scored after depth matching, in which each cell above the target is redrawn from its own count vector by multivariate hypergeometric sampling to exactly 2,000 or 4,000 UMI. The marker axis is the within-cell log_2_ ratio of ten universal fibroblast markers (*PI16*, *COL15A1*, *DPT*, *SCARA5*, *CD34*, *PCOLCE2*, *SEMA3C*, *MFAP5*, *IGFBP6*, *CLEC3B*) [14] to ten myofibroblast markers (ACTA2, TAGLN, CNN1, MYL9, MYH11, DES, POSTN, THY1, TPM1, TPM2). Terciles of each axis were taken within each donor. Universal multipotent fibroblasts are the cells in the top tercile of both axes and consensus differentiated cells those in the bottom tercile of both, with a minimum of 25 cells per donor per class.

### Trajectory and RNA velocity

Trajectories were reconstructed in Monocle 3 [16] per condition, at 400 cells per library so that cells per library are equal by construction, with donor correction by align_cds and the root at the highest CytoTRACE 2 cell. Each arm was run at its full library count and again at six libraries over five random draws. RNA velocity was estimated per condition with the dynamical model of scVelo [17] and projected onto the integrated embedding. Coherence is the cosine between the velocity of a cell and the mean velocity of its thirty nearest neighbours; alignment is the cosine between the velocity and the local gradient of an ordering, estimated by ordinary least squares across its fifty nearest neighbours and signed so that positive values point towards the differentiated end.

### Somatic mutation

Per-gene mutation burden was normalized for target size and related to the SSc expression change after residualising both variables on gene length. Substitution classes were collapsed to the pyrimidine strand and the fraction of each substitution class computed within deciles of transcription-unit length; because every class shares the same genes, length and callability cancel.

## Statistics and software

Tests are two-sided unless stated. Multiple testing is controlled by Benjamini-Hochberg within each family of tests, and empirical *P* values are two-sided and derived from the matched nulls described above. Analyses were performed in Python 3.12 (numpy, pandas, scipy, statsmodels, scikit-learn, scanpy, anndata, scVelo) and R 4.6.2 (Seurat 5.4.0, monocle3 1.4.27). Figures were built as native editable PowerPoint shapes with python-pptx; every figure has a source-data workbook.

## Data availability

All primary data are public under the accessions above. The exome data supporting the mutation analyses are described in [11]. Per-figure source data are provided in Supplementary Data.

## Supplementary Figures

**Supplementary Figure S1.**
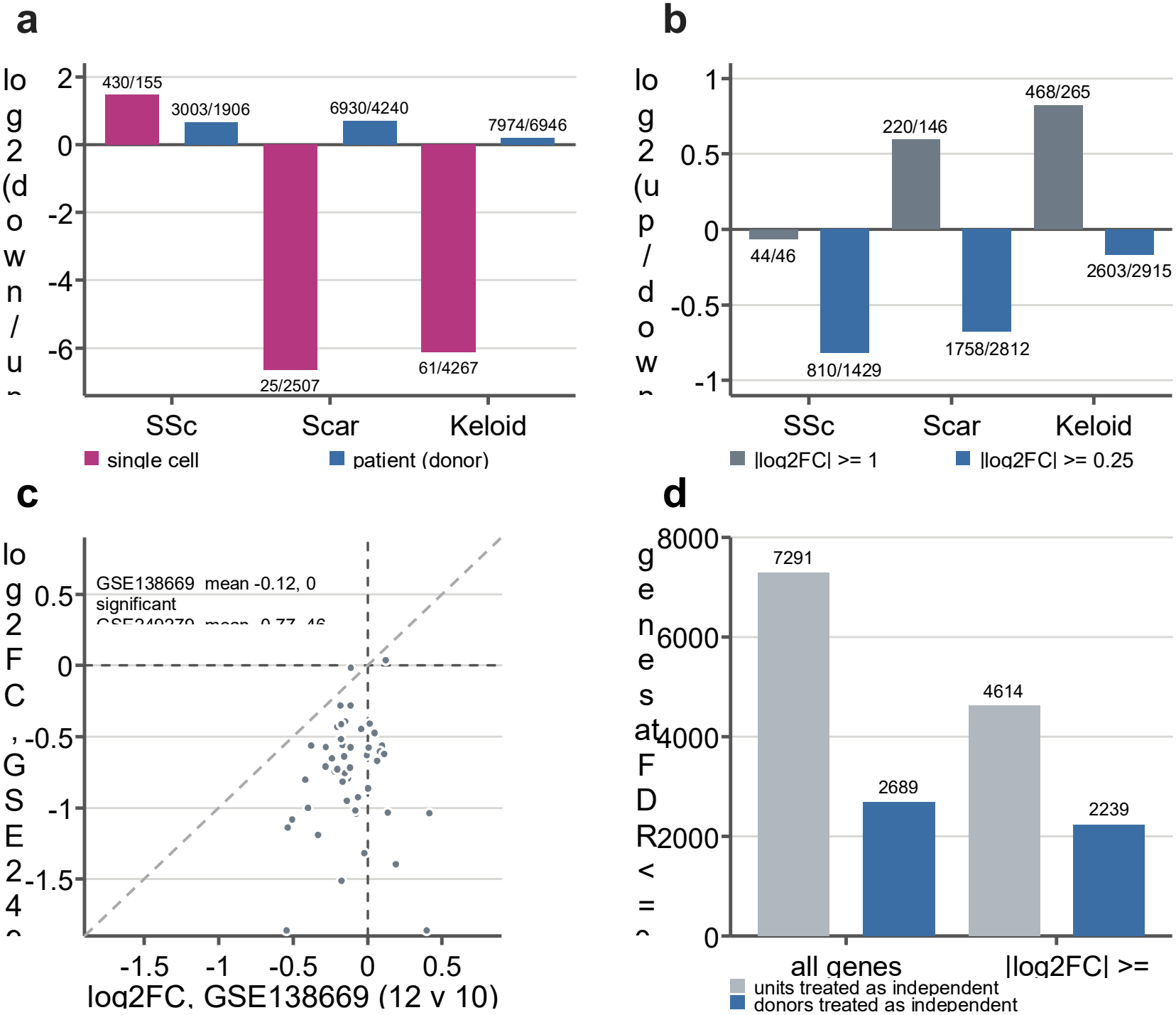
Direction of transcriptional change depends on analytical aggregation level and fold-change threshold. **(a)** Ratio of downregulated to upregulated genes (log2 scale) comparing cell-level versus donor-level differential expression (FDR ≤ 0.05, |log2FC| ≥ 0.25, pooled across superficial, reticular, and contractile fibroblasts). Bar labels show down/up gene counts: 3,003/1,906 in SSc, 6,930/4,240 in hypertrophic scar, and 7,974/6,946 in keloid at the single-cell level, versus 25/2,507, 61/4,267, and 430/155 at the donor level. **(b)** Ratio of upregulated to downregulated genes across fold-change stringency thresholds: at |log2FC| ≥ 1 all three conditions are mildly up-dominant (44/46 in SSc, 220/146 in scar, and 468/265 in keloid), whereas at |log2FC| ≥ 0.25 all three shift toward downregulation (810/1,429, 1,758/2,812, and 2,603/2,915). **(c)** Cross-cohort comparison of per-gene log2FC for the 134-gene transcriptional regulator panel between GSE138669 (12 SSc vs. 10 normal donors; mean −0.12, 0 significant) and GSE249279 (21 SSc vs. 10 normal donors; mean −0.77, 46 significant; Spearman ρ = 0.08, P = 0.57). **(d)** Number of genes reaching FDR ≤ 0.05 when fibroblast subtype units are treated as independent (7,291 across all genes; 4,614 at |log2FC| ≥ 0.25) versus when donors are treated as the independent unit of analysis (2,689 and 2,239, respectively).

**Supplementary Figure S2.**
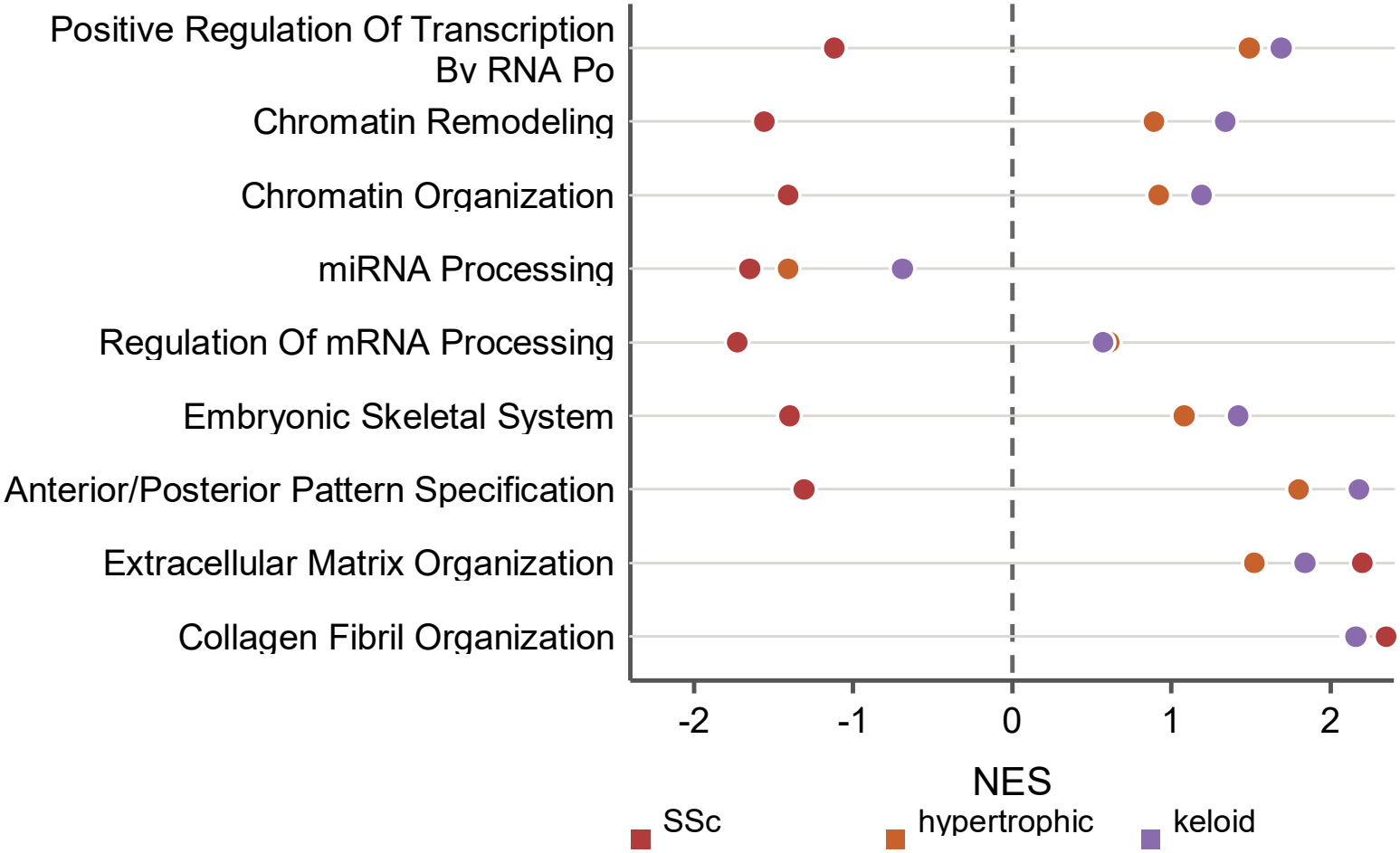
Normalised enrichment scores for the nine remaining pathways from donor-level GSEA. Normalised enrichment scores (NES) across SSc, hypertrophic scar, and keloid from the same preranked gene set enrichment analysis shown in Fig. 1d (completing the twelve-term panel). Positive values indicate enrichment among upregulated genes; SSc exhibits negative enrichment across every transcription and RNA-processing term, whereas hypertrophic scar and keloid show positive enrichment.

**Supplementary Figure S3.**
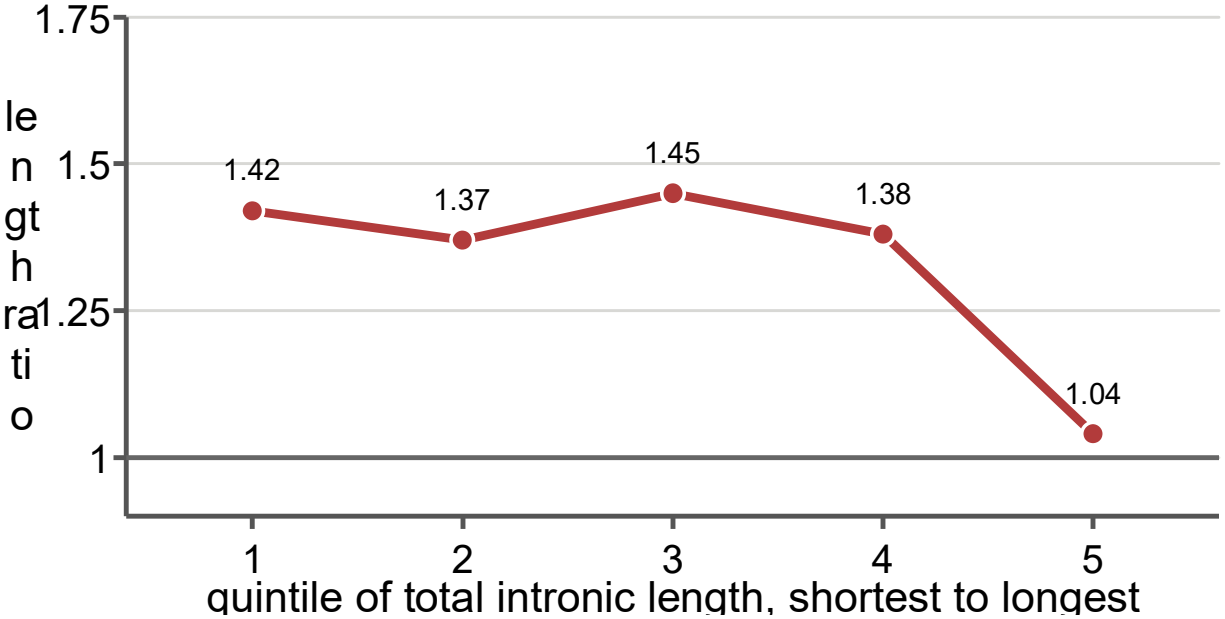
Exonic length-dependent transcriptional decline persists within quintiles of intronic length. Ratio of median union exonic length between downregulated and upregulated genes (SSc vs. normal skin at the donor level) recomputed within each of five quintiles of total intronic length (shortest to longest: 1.42, 1.37, 1.45, 1.38, and 1.04). The ratio remains above unity across all five quintiles, demonstrating that exonic length bias is not an artefact of intronic read capture.

**Supplementary Figure S4.**
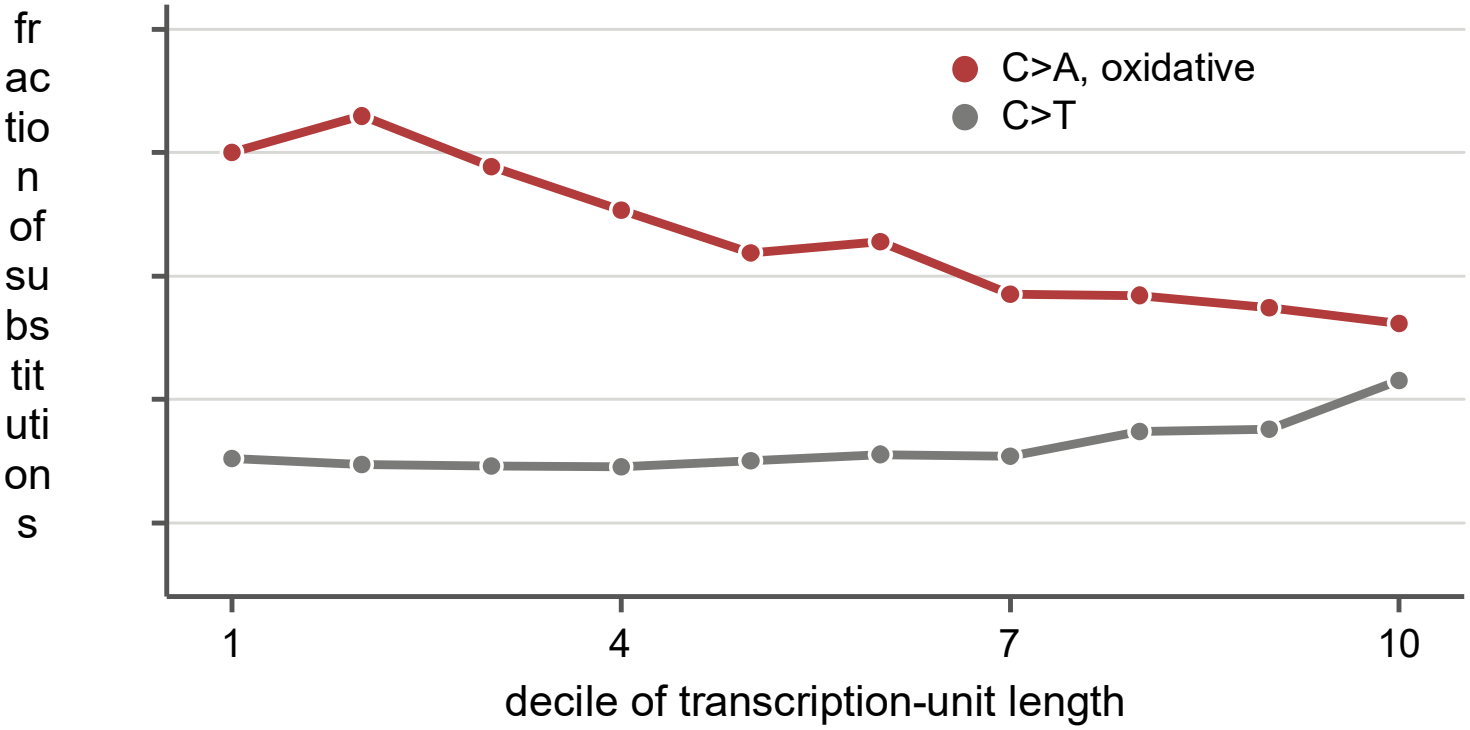
Oxidative somatic substitutions do not accumulate in long transcription units. **(a)** Fraction of single-base substitution classes (collapsed to the pyrimidine strand; 9,813 substitutions per decile) across deciles of transcription-unit length (median length rising from 5,385 bp in decile 1 to 464,192 bp in decile 10) from whole-exome sequencing of SSc skin and cultured dermal fibroblasts. Because all substitution classes are evaluated across identical gene sets within each decile, gene length and sequencing callability cancel. The oxidative C>A fraction declines from 0.400 in the shortest decile to 0.331 in the longest, opposing the accumulation predicted by template-roadblock stalling.

**Supplementary Figure S5.**
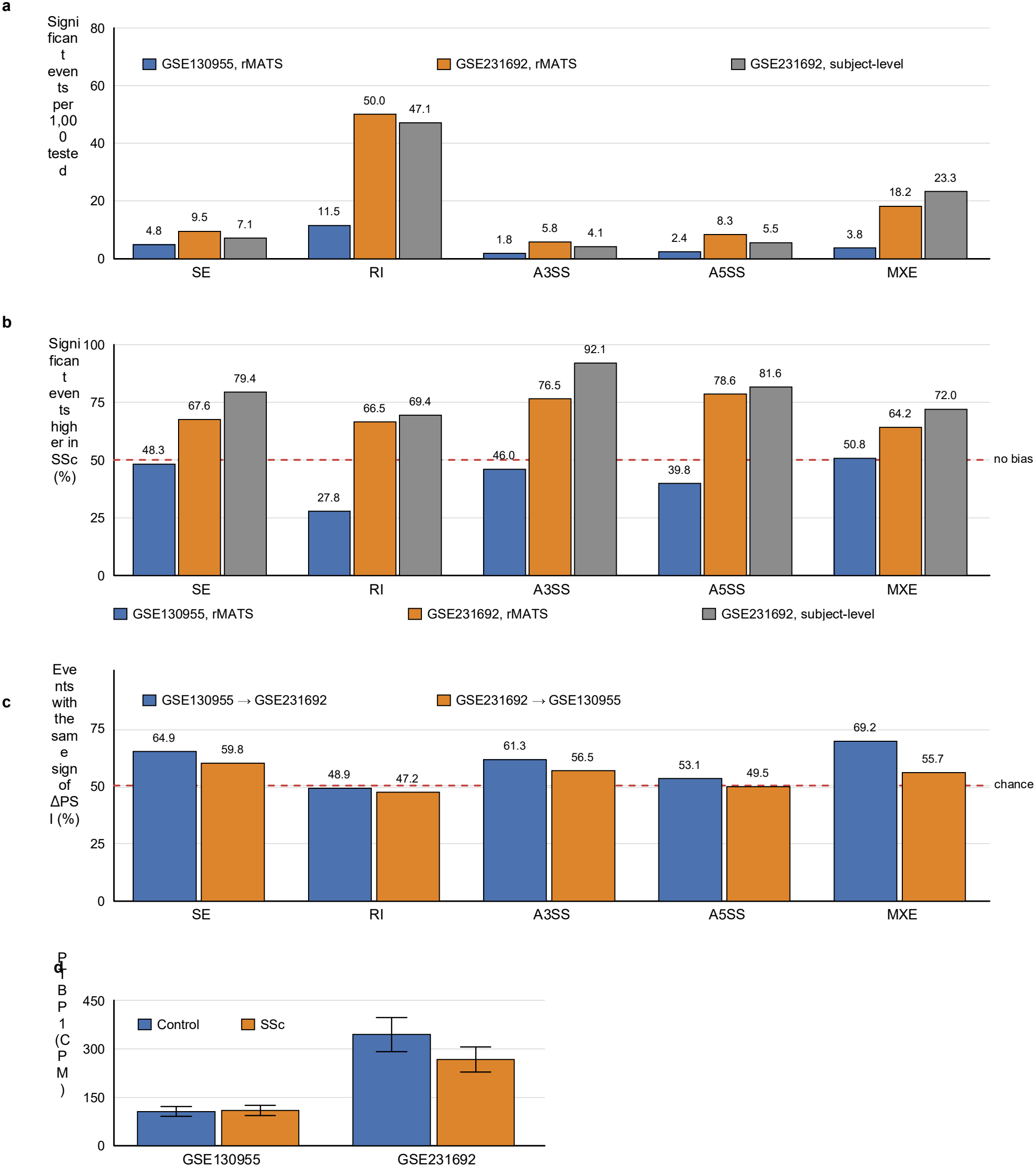
Alternative splicing in systemic sclerosis skin across two bulk cohorts. **(a)** Significant differential splicing hit rate (events at FDR ≤ 0.05 per 1,000 testable events) across skipped exons (SE), retained introns (RI), alternative 3′ and 5′ splice sites (A3SS, A5SS), and mutually exclusive exons (MXE) in GSE130955 (rMATS) and GSE231692 (rMATS and subject-level baseline Mann-Whitney analysis, one baseline biopsy per subject). **(b)** Percentage of significant events with higher inclusion (ΔPSI > 0) in SSc relative to controls (dashed line denotes 50% directional neutrality). In GSE130955, all classes sit near 50% except retained introns, which skew toward higher retention in controls (27.8% higher in SSc; 72.2% higher in controls), whereas GSE231692 shows increased inclusion across all classes. **(c)** Cross-cohort directional replication (percentage of discovery events at FDR ≤ 0.05 sharing the same sign of ΔPSI when matched by chromosome, strand, and splice-junction coordinates; dashed line denotes 50% chance). Skipped exons replicate directionally in both directions (64.9% [431/664] from GSE130955 to GSE231692, P = 1.3 × 10 ¹; 59.8% [295/493] reciprocally, P = 1.4 × 10; two-sided binomial test), whereas retained introns do not (48.9% and 47.2%, P = 0.77 and 0.17). **(d)** PTBP1 transcript abundance (counts per million, CPM; mean ± SD) in controls versus SSc baseline subjects in GSE130955 (n = 33 vs. 48, +3.3%, P = 0.43) and GSE231692 (n = 14 vs. 36, −22.5%, P = 8.8 × 10, two-sided Mann-Whitney U test).

**Supplementary Figure S6.**
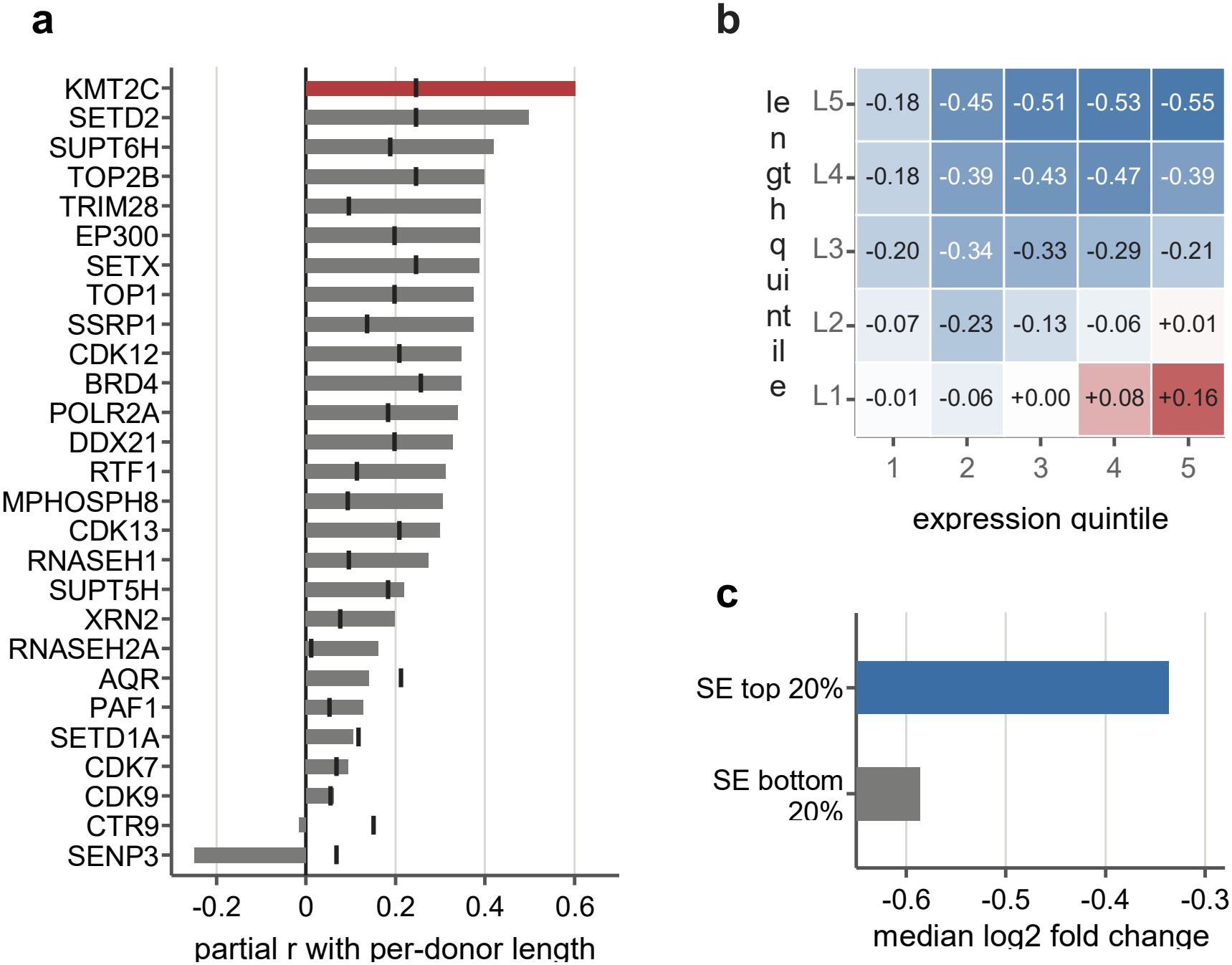
Donor-level transcriptional regulators and genomic determinants of length-biased decline. **(a)** Partial Spearman correlation between individual factor expression and the per-donor expression-versus-length slope across 93 SSc donors in the sorted CD90+ fibroblast cohort (adjusted for library size and top-50 transcript fraction). Observed correlations were tested against 114–206 background genes matched on union exonic length and expression deciles (vertical ticks mark null medians; red: Benjamini-Hochberg q < 0.05 across all 27 tested factors). Only KMT2C exceeds its matched null after correction; Pol II Ser2 kinases (CDK9, CDK12, CDK13, CDK7), BRD4, EP300, topoisomerases (TOP1, TOP2B), and R-loop resolution factors (SETX, RNASEH1, RNASEH2A, DDX21, XRN2, AQR) do not differ from matched nulls (CDK9 r = +0.06, empirical P = 0.64). **(b)** Median donor-level log2FC (SSc vs. normal in GSE249279) across a 5 × 5 grid of union exonic length quintiles (L1–L5) and baseline expression quintiles (minimum 367 genes per cell), showing length-dependent loss across all expression strata. **(c)** Median donor-level log2FC within the longest third of genes comparing the top versus bottom quintiles of dbSUPER super-enhancer breadth (number of tissues with a super-enhancer within 50 kb of the transcription start site; −0.336 vs. −0.586, two-sided Mann-Whitney P = 4.6 × 10 ²), demonstrating relative protection of super-enhancer-associated genes.

**Supplementary Figure S7.**
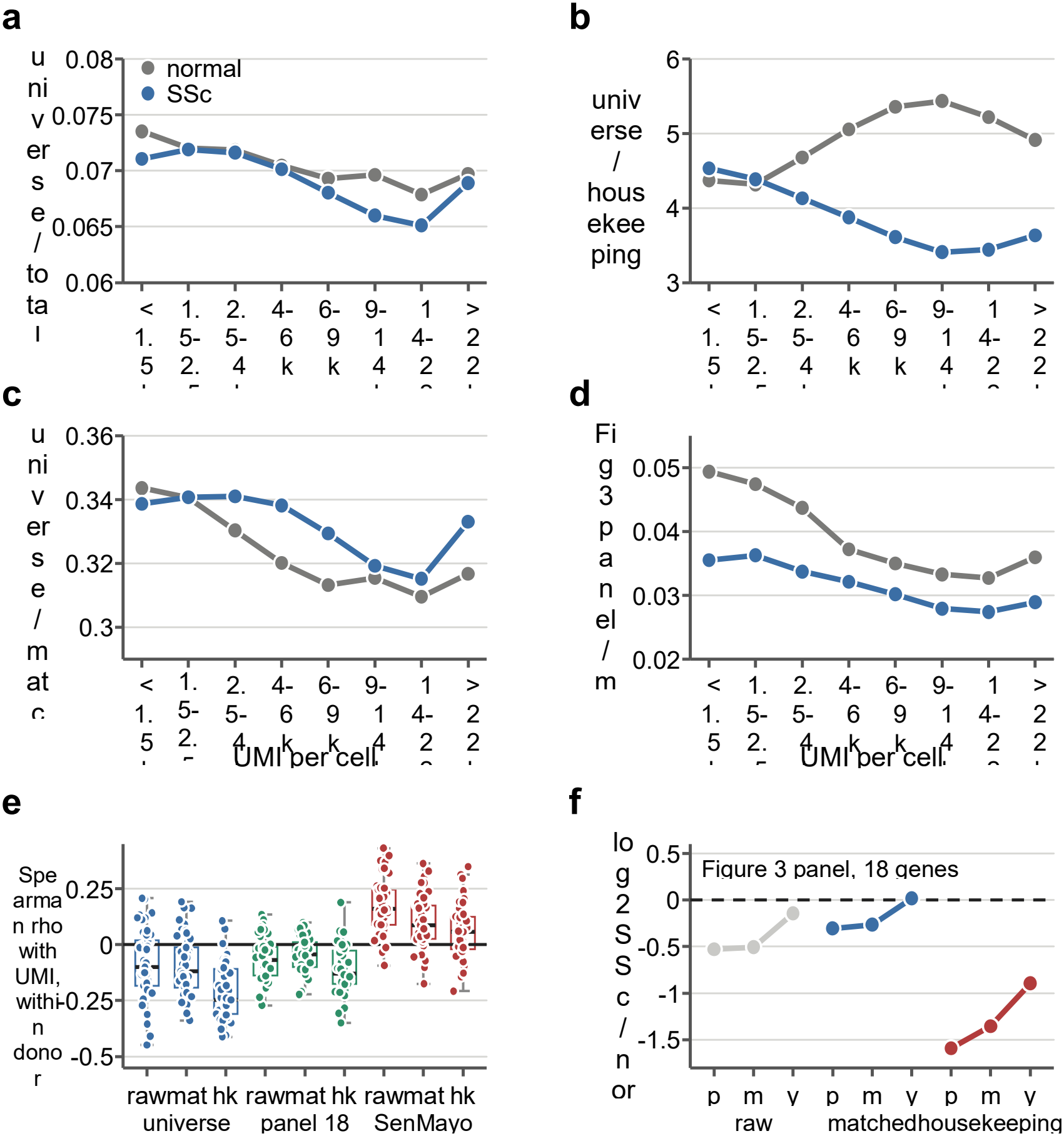
Normalization denominator governs apparent chromatin-regulator depletion across sequencing depth. (a–d) Expression of the full chromatin-regulator universe and the 18-gene chromatin panel across bins of per-cell UMI depth in GSE249279 (149,032 fibroblasts across 21 SSc and 10 normal donors) under three normalization schemes: raw fraction of total UMIs **(a)**, ratio to a housekeeping gene set **(b)**, and within-cell ratio to length- and expression-matched control gene sets for the full chromatin universe **(c)** and the 18-gene panel **(d)**. Raw UMI fraction declines monotonically with sequencing depth in both groups, and housekeeping scaling introduces an artificial depth-dependent divergence that reaches 2.0-fold above 9,000 UMIs; matched-control scaling eliminates depth dependence, collapsing the universe-wide difference while preserving a depth-invariant deficit in the 18-gene panel. **(e)** Median within-donor Spearman correlation with per-cell UMI count across normalization methods for the chromatin universe, 18-gene panel, and SenMayo module. **(f)** Effect sizes (log2 SSc/normal) across progenitor (p), intermediate (m), and myofibroblast (y) strata under raw, matched-control, and housekeeping scaling, showing that only matched-control scaling eliminates spurious depletion in the differentiated myofibroblast stratum.

**Supplementary Figure S8.**
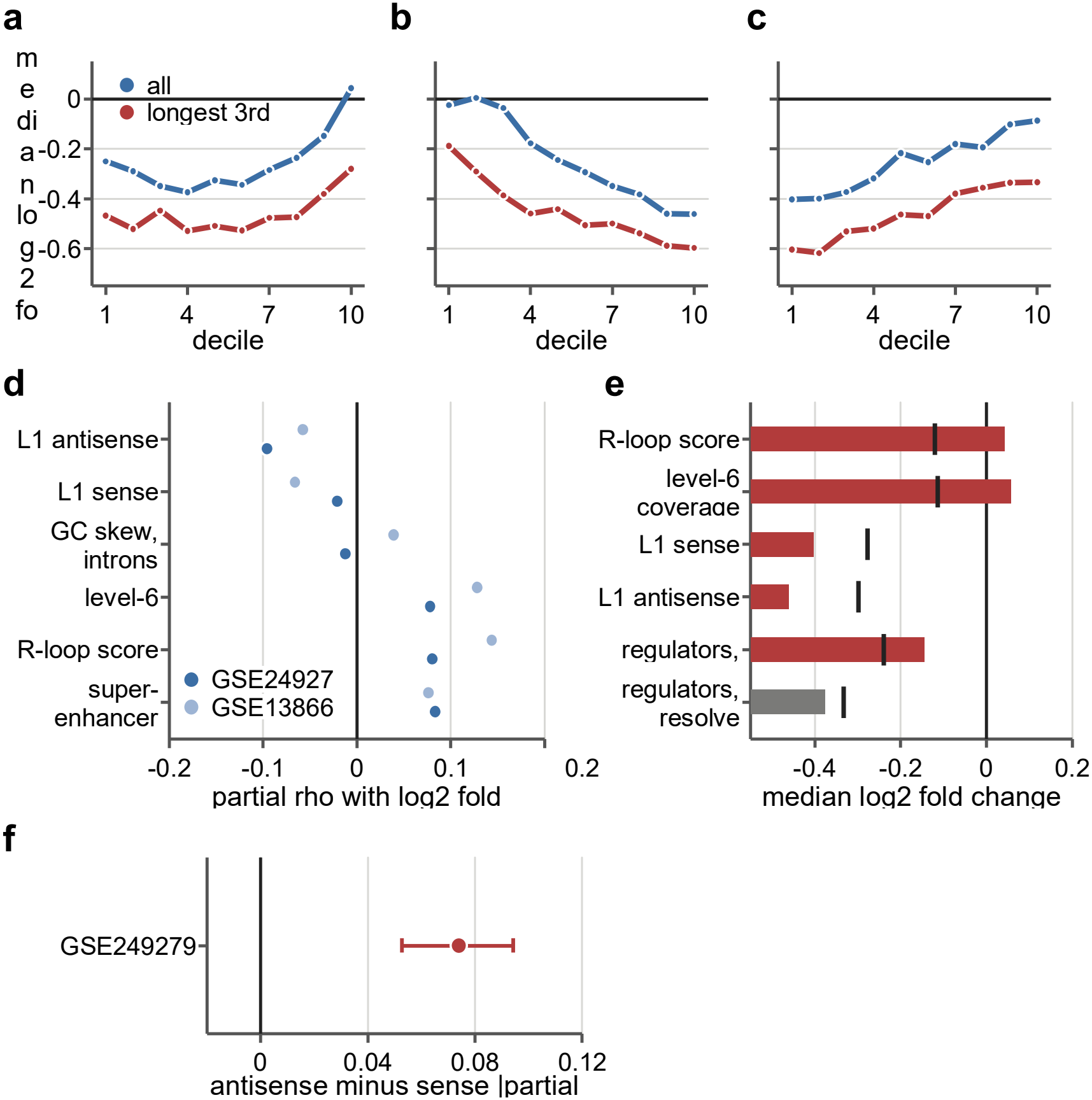
Genomic sequence features predicting gene-length-dependent transcriptional loss. (a–c) Median donor-level log2FC (SSc vs. normal in GSE249279) across deciles of R-loopBase V2 score density **(a)**, intronic antisense LINE-1 density **(b)**, and dbSUPER super-enhancer breadth **(c)**, plotted across all expressed genes and restricted to the longest third of genes. Persistence of each gradient within the longest third confirms independence from gene length. **(d)** Partial Spearman correlation of each genomic feature with donor-level log2FC in GSE249279 and GSE138669 after adjusting for union exonic length, baseline expression in normal fibroblasts, intronic length, gene-body GC content, and intronic GC skew. All associations retain sign and significance after GC adjustment, whereas GC skew itself shows no association in either cohort. **(e)** Median fold change of feature-defined gene sets benchmarked against 3,000 draws of length- and expression-matched background genes. **(f)** Difference in absolute partial correlation between antisense and sense intronic LINE-1 density in GSE249279 with 95% confidence interval across 2,000 gene bootstraps (0 of 2,000 bootstraps ≤ 0; sense and antisense orientations show equivalent negative correlations in GSE138669).

**Supplementary Figure S9.**
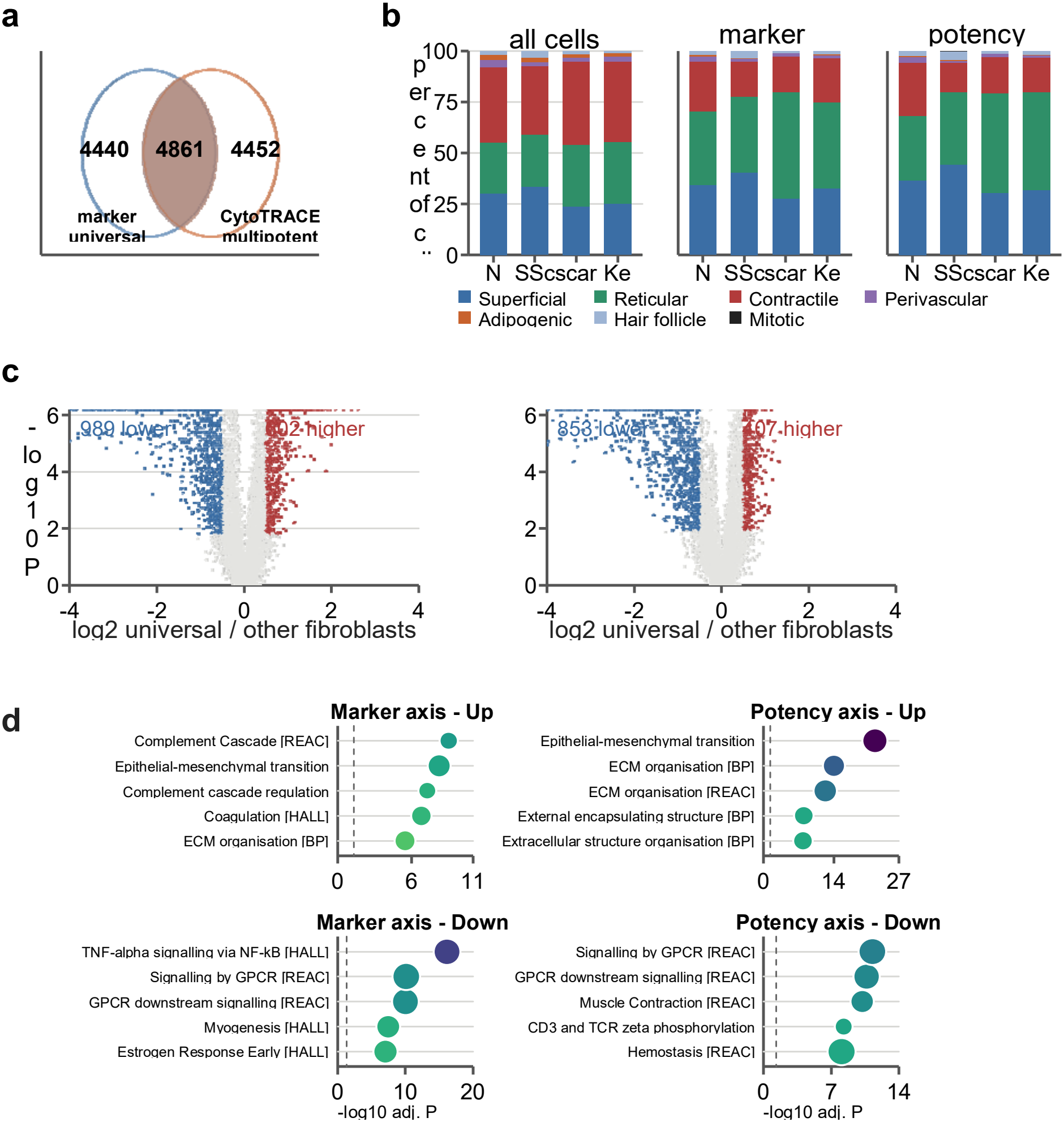
Single-axis definitions independently recover the universal and differentiated fibroblast programmes. **(a)** Overlap between cells in the top donor tercile of the universal-to-myofibroblast marker axis and the CytoTRACE 2 potency axis across 28,021 cells (4,861 UMF; Jaccard index 0.353; median within-library Spearman ρ = 0.551, interquartile range 0.456–0.697 across 73 libraries; 6,185 consensus differentiated cells at the opposite pole). **(b)** Fibroblast subtype composition across all cells and within single-axis universal compartments, showing progressive depletion of contractile fibroblasts from 37.7% overall to 20.2% (marker axis), 18.9% (potency axis), and 16.4% (UMF). **(c)** Within-donor differential expression in normal skin (28 donors, two-sided Wilcoxon signed-rank test) comparing single-axis universal cells against all other fibroblasts of the same donor (602 upregulated and 989 downregulated genes on the marker axis; 407 and 853 on the potency axis; vs. 336 and 1,236 for consensus UMF). **(d)** Pathways over-represented at the universal (Up) and differentiated (Down) poles of each single-axis definition (FDR < 0.05, |log2FC| ≥ 0.5, with the 20 axis-defining marker genes excluded prior to marker-axis enrichment). Both independent axes converge on extracellular matrix organization at the universal pole and contractile/GPCR signalling at the differentiated pole.

**Supplementary Figure S10.**
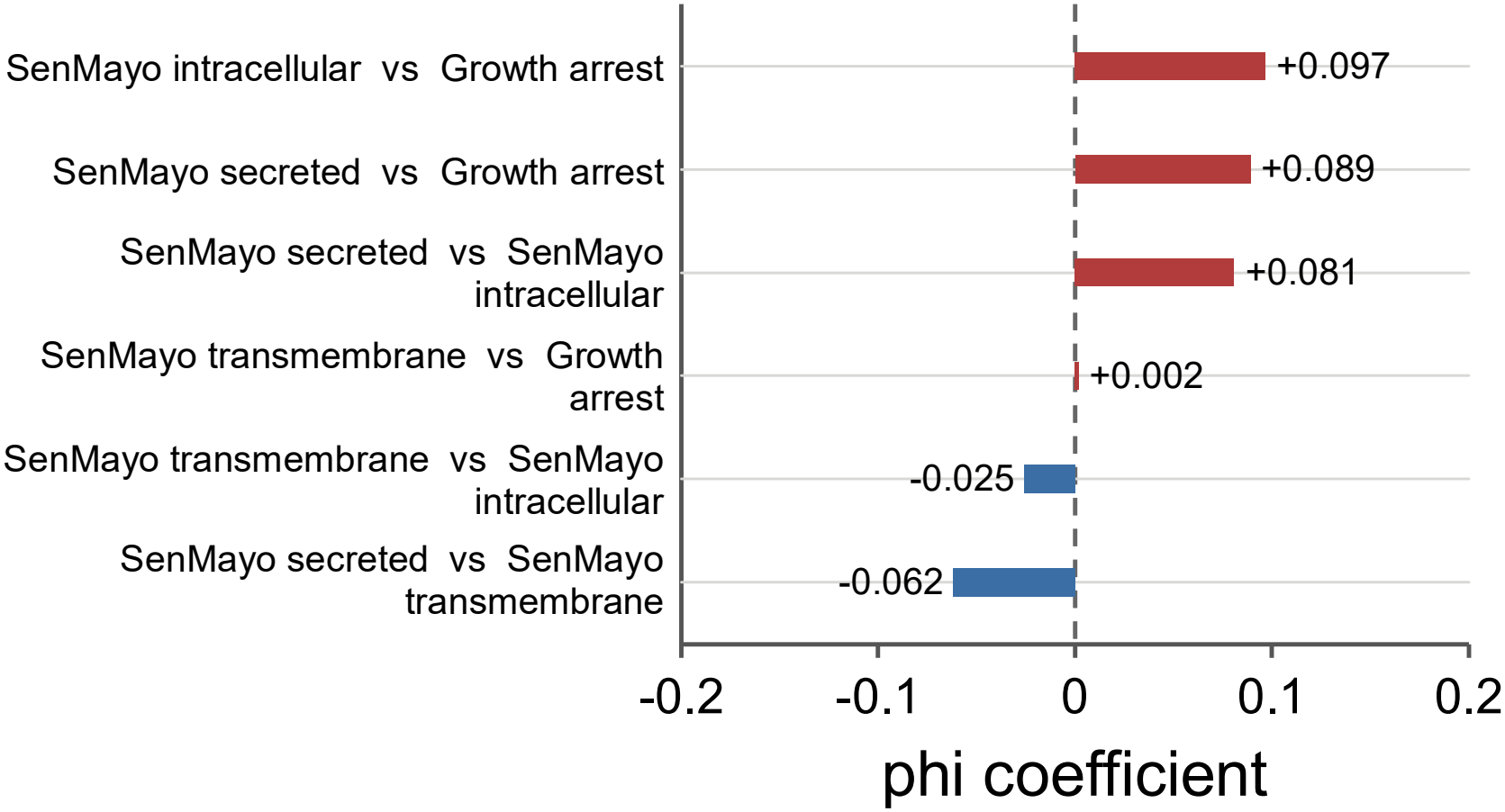
Individual senescence components are nearly independent in normal human skin. **(a)** Pairwise phi correlation coefficients among binary high-state calls (>75th percentile of dataset-matched normal cells) for the secreted, transmembrane, and intracellular arms of SenMayo and the ten-gene growth-arrest module across 47,188 normal-skin fibroblasts from four datasets. No pairwise correlation exceeds φ = 0.097, and the transmembrane arm correlates negatively with the remaining components, explaining why single-module elevation occurs without committing cells to the composite pseudosenescent state (≥3 of 4 modules above threshold; 6.2% baseline prevalence in normal skin). Source data are provided in Supplementary Data (SF_S10_module_phi).

**Supplementary Figure S11.**
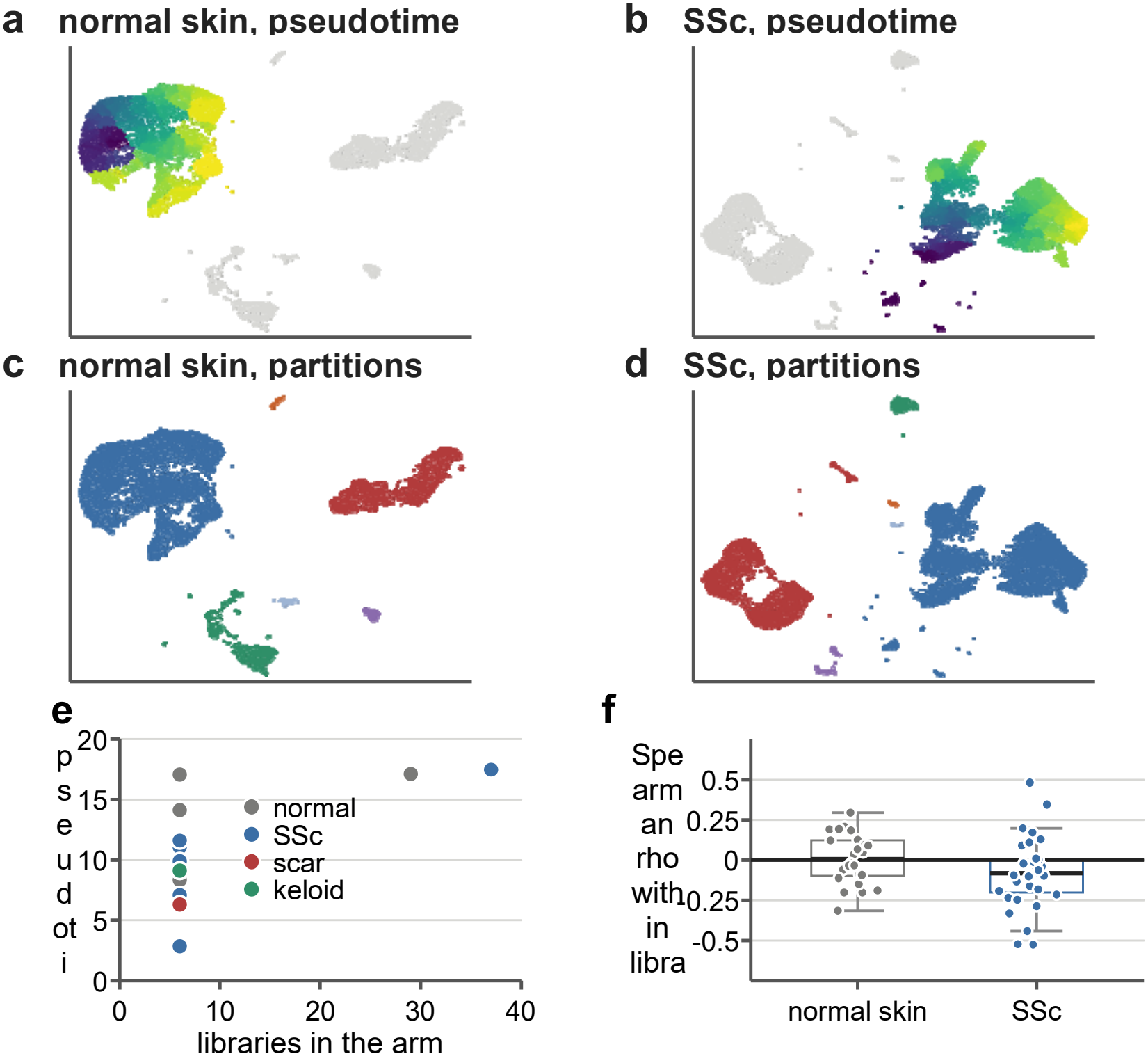
Monocle 3 trajectory extent scales with library count. (a, **b)** Monocle 3 UMAP embeddings (400 cells per library, batch-corrected via align_cds, rooted at the cell with highest CytoTRACE 2 score) coloured by pseudotime in normal skin (10,764 cells, 29 libraries) **(a)** and SSc (12,501 cells, 37 libraries) **(b)**; grey cells reside in graph partitions disconnected from the root and lack defined pseudotime (65% of cells reachable from the root in both conditions; pseudotime ranges 17.1 and 17.5). **(c, d)** The same embeddings coloured by graph partition (six partitions in both normal skin and SSc, largest partition holding 65% of cells; four partitions in hypertrophic scar and keloid, largest holding 61% and 53%). **(e)** Pseudotime range plotted against the number of libraries entering each trajectory reconstruction across all 16 runs (full-cohort runs plus five random draws of six libraries per condition; Spearman ρ = +0.576, P = 0.0195), showing that library count governs trajectory extent. **(f)** Within-library Spearman correlation between Monocle 3 pseudotime and CytoTRACE 2 potency score for libraries with ≥100 rooted cells (positive in 12 of 24 normal libraries; median ρ = +0.006). Source data are provided in Supplementary Data (SF_S11_all_32_runs to SF_S11_f_per_library_rho) and Fig. 4 source data (F4_fi_percell).

**Supplementary Figure S12.**
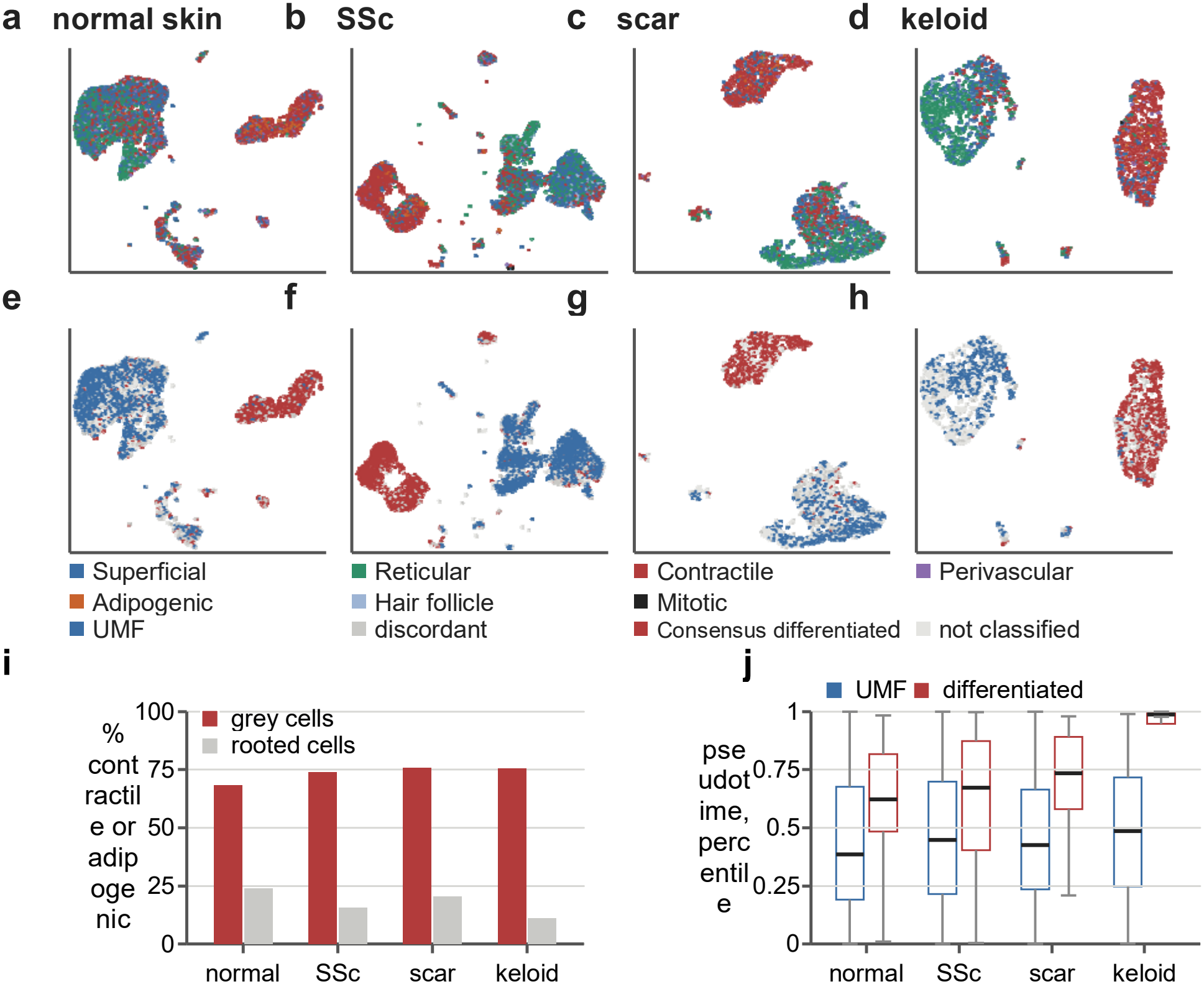
Cellular composition and compartment ordering along Monocle 3 trajectories. (a–d) Monocle 3 UMAP embeddings from Supplementary Fig. S11 coloured by annotated fibroblast subtype across normal skin **(a)**, SSc **(b)**, hypertrophic scar **(c)**, and keloid **(d)**. **(e– h)** The same embeddings coloured by consensus compartment assignment: UMF (blue), consensus differentiated (red), discordant between marker and potency axes (dark grey), and unclassified middle-tercile cells (pale grey). **(i)** Subtype breakdown of unrooted grey cells versus rooted cells, showing that disconnected partitions lacking defined pseudotime (35–47% of cells across conditions) correspond to the contractile and adipogenic fibroblast compartments. **(j)** Pseudotime percentile rank of UMF versus consensus differentiated cells among rooted cells in each condition. UMF occupy significantly earlier pseudotime positions across all testable conditions (median raw pseudotime 9.61 vs. 14.14 in normal skin, 10.38 vs. 13.08 in SSc, 2.92 vs. 5.91 in scar, all P < 1 × 10 by two-sided Mann-Whitney U test; keloid 5.71 vs. 9.12, untested due to n = 8 rooted differentiated cells).

**Supplementary Figure S13.**
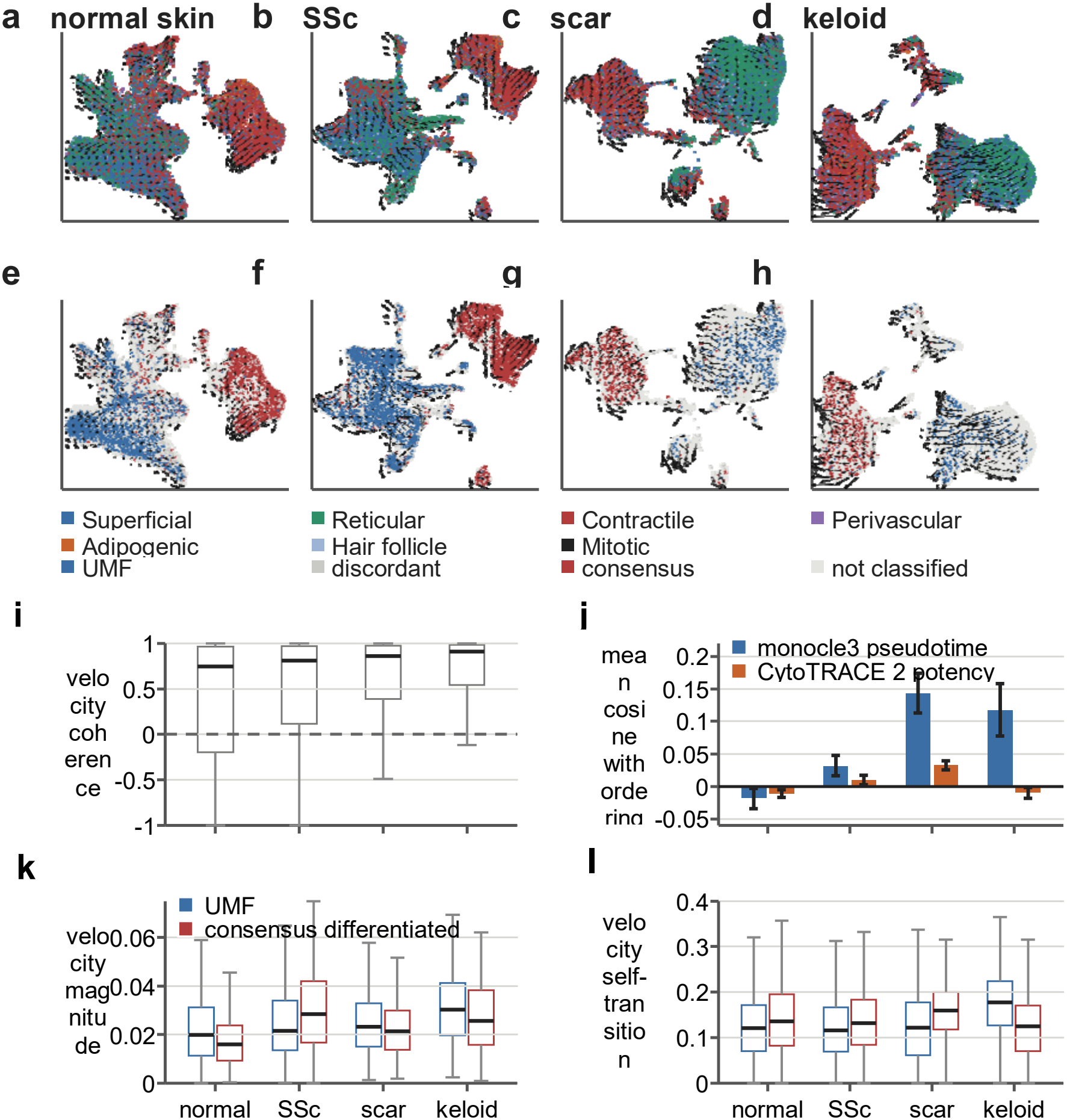
Dynamical RNA velocity is locally coherent but shows no net directional flow along differentiation orderings. (a–d) Integrated fibroblast UMAP embeddings coloured by annotated subtype across normal skin (47,172 cells) **(a)**, SSc (36,727 cells) **(b)**, hypertrophic scar (37,952 cells) **(c)**, and keloid (23,247 cells) **(d)**, overlaid with grid-averaged dynamical RNA velocity vectors (scVelo, 28 × 28 grid on a common scale). **(e–h)** The same embeddings coloured by consensus compartment classification (UMF, blue; consensus differentiated, red; discordant, dark grey; unclassified, pale grey). **(i)** Local velocity coherence (cosine similarity between each cell’s velocity vector and the mean velocity of its 30 nearest neighbours; medians 0.74 in normal skin to 0.91 in keloid, 71–86% positive). **(j)** Directional alignment (mean cosine similarity and bootstrap 95% confidence interval) of single-cell velocity vectors with the local gradient of Monocle 3 pseudotime and reversed CytoTRACE 2 potency (signed so positive values point toward the differentiated pole). Mean alignment in normal skin and SSc is near zero (−0.017 and +0.031 against pseudotime; −0.012 and +0.009 against potency). **(k, l)** Velocity vector magnitude **(k)** and dynamical self-transition probability **(l)** comparing UMF and consensus differentiated cells, showing higher kinetic activity and lower self-transition stasis at the UMF pole.

**Supplementary Figure S14.**
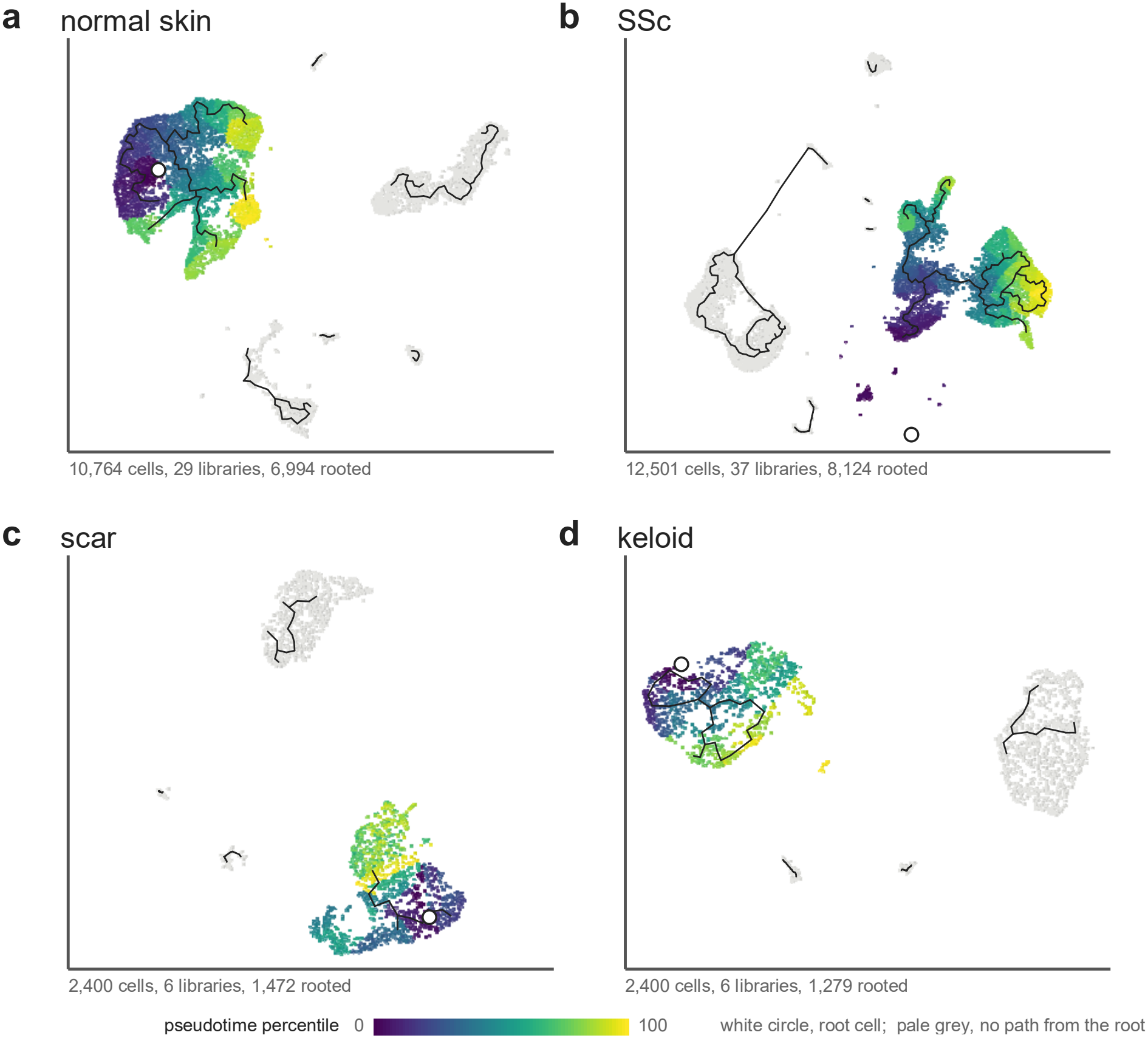
Learned Monocle 3 principal graphs across conditions. (a–d) Principal graphs fitted by learn_graph (default parameters) overlaid on condition-specific Monocle 3 UMAP embeddings (400 cells per library) for normal skin (29 libraries, 10,764 cells, 263 edges, 6 partitions) **(a)**, SSc (37 libraries, 12,501 cells, 365 edges, 6 partitions) **(b)**, hypertrophic scar (6 libraries, 2,400 cells, 57 edges, 4 partitions) **(c)**, and keloid (6 libraries, 2,400 cells, 84 edges, 4 partitions) **(d)**. Cells are coloured by within-condition pseudotime percentile rank (scale as in Fig. 4); white circles mark the highest-CytoTRACE 2 root cell, and pale grey cells reside in disconnected components lacking a graph path to the root (predominantly contractile and adipogenic fibroblasts; 65.0%, 65.0%, 61.3%, and 53.3% of cells rooted across the four conditions, respectively). Graph edge count scales with library number per condition.

